# An oxytocin neuron salience signal for caregiving of sick offspring

**DOI:** 10.64898/2026.12.19.775494

**Authors:** Asha Y. Caslin, Kelvin Quiñones-Laracuente, Gurket Kaur, Keelin M. O’Neil, Jayeeta Basu, Robert C. Froemke

## Abstract

Animals must sense the state of others and choose to approach, sometimes at risk to themselves. How the brain supports such precisely-timed social decisions is unknown. Here we examine the neural mechanisms that allow mother mice to sense sickness and approach pups to provide care. Dams preferentially approached and huddled with familiar sick pups, improving pup recovery. Recordings from optically-identified oxytocin neurons of paraventricular nucleus of the hypothalamus (PVN) revealed that these neurons predicted maternal approach to sick pups about half a second before interactions began. Chemogenetic silencing of parvocellular but not magnocellular PVN oxytocin neurons abolished approach toward sick pups. These results show that parvocellular PVN oxytocin neurons convey a social salience signal useful for detecting and resolving sensory cues required for parental care. This system enables parental animals to overcome aversion to inputs potentially signaling hazards to promote approach and caregiving for others in need of help.

## Introduction

Caregiving requires that animals attend to other individuals, and respond flexibly to their state and needs. A fundamental question is how neural circuits enable animals to make decisions for approaching or avoiding conspecifics depending on their inferred goals or states. One major aversive state that must be sensed is sickness. Sickness behaviors, such as malaise, reduced social investigation, and altered appetite, are conserved across species and share identifiable sensory cues that could be used to recognize sickness in others^1–5^. Healthy individuals avoid sick conspecifics to limit pathogen exposure and contagion^6,7^, likely by detecting sickness-related sensory cues^8,9^. However, there are contexts in which this avoidance must be adaptively switched^10^, as when caregivers attend to young offspring emitting distress cues such as infant cries^11^. Here we aimed to identify a neural mechanism in the parental brain for suppressing avoidance of aversive social cues in order to support maternal caregiving of offspring, and whether this parental care could then positively affect health outcomes of sick juveniles.

We focused our studies on the mammalian central oxytocin system. Oxytocin is a neuropeptide involved in maternal care, social behavior, and stress regulation^12–23^. Central oxytocin signaling is believed to be pro-social and/or enhance the salience of social information^14^, but to date there are no direct recordings from oxytocin neurons during social decision-making to provide support for or against either hypothesis. Oxytocin neurons in the paraventricular nucleus of the hypothalamus (PVN) project centrally for regulation of social cognition and behavior, and to the posterior pituitary for control of physiological processes including lactation and parturition^15,24–27^. Nursing and labor are prolonged processes, with high levels of systemic oxytocin release via pulsatile bursting over minutes to hours^28,29^, but if and how oxytocin neurons support rapid sensory processing or behavioral choices on the timescale of seconds or faster remains unclear^30^. Furthermore, PVN oxytocin neurons comprise at least two major subtypes, magnocellular (Magno OT) and parvocellular (Parvo OT), with distinct electrical properties, morphologies, and projections^26,31–34^. Here, we combine chronic photo-tagged silicon probe recordings, closed-loop optogenetics, and intersectional chemogenetics to determine how distinct subtypes of PVN oxytocin neurons contribute to dynamics underlying social decisions.

## Results

We first aimed to determine if mother mice (‘dams’) could sense sickness in their offspring. To induce sickness, we injected postnatal day (P) 14 pups with lipopolysaccharide (LPS, 1 mg/kg), which causes inflammation without being transmissible. Age-matched controls received an equivalent volume of saline. Prior to behavioral testing, a dam and single pup were first habituated together for 24 hours in a custom-designed long-term behavioral monitoring box (**Fig. 1A**). Following habituation, pups were injected with either LPS or saline, and video was recorded continuously for 48 hours. Pup weight and food consumption were also recorded.

**Fig. 1.**
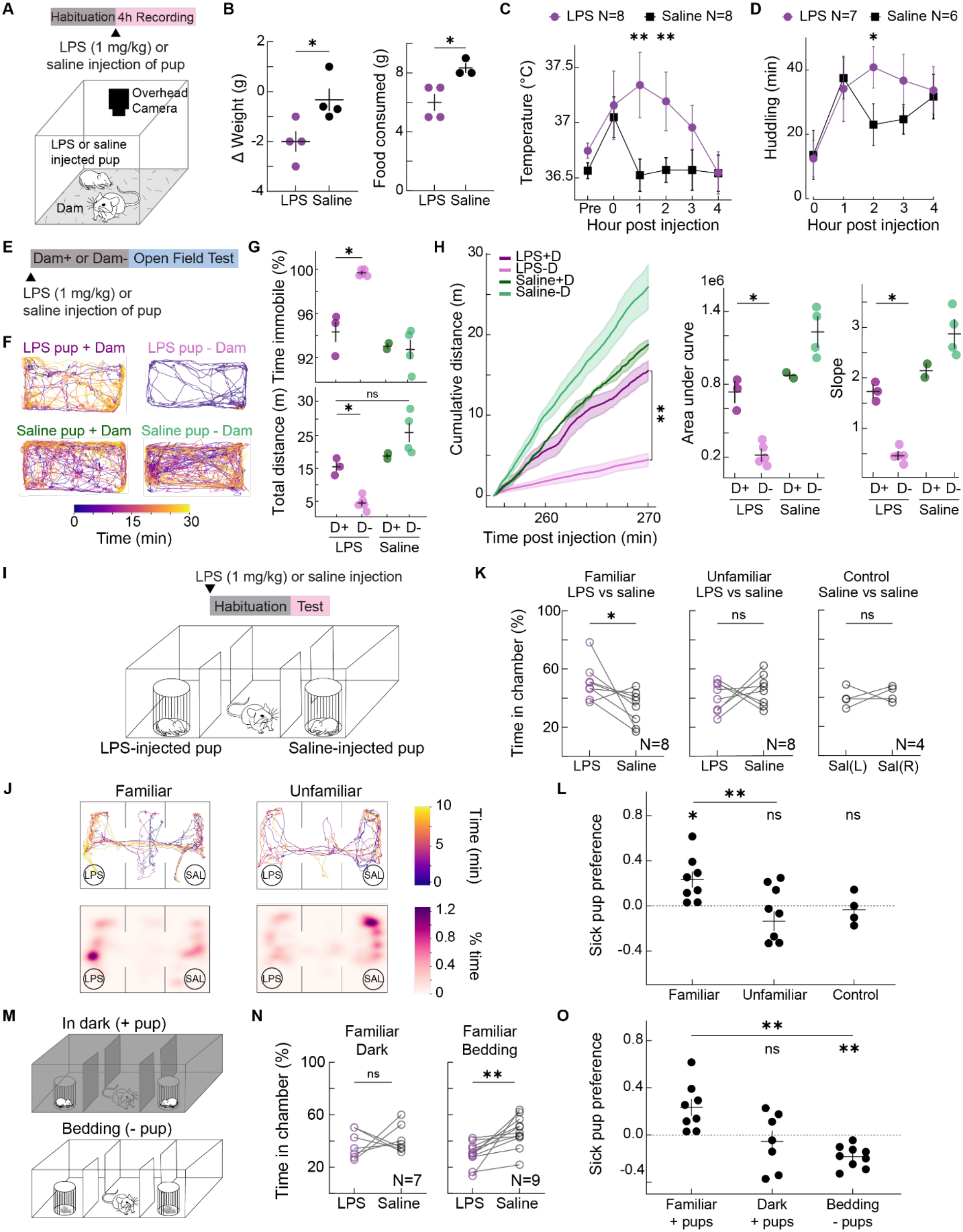
Mouse dams show preference for sick P14 pups. (**A**) Dam-pup dyads were recorded for 48 hrs after pups received LPS or saline. (**B**) LPS pups had lower body weight and dyads had lower food intake (weight: p=0.03, food: p=0.02, two-tailed Welch’s t-test, N=4 LPS-injected, N=3-4 saline-injected). (**C**) Body temperature was elevated in LPS pups (LMM REML, p=0.005; treatment × time: p=0.047, Tukey’s, hour 1: p=0.0004, hour 2: p=0.003; N=8/group). (**D**) Huddling was higher in LPS dyads (LPS, purple; LMM REML, main effect of time, p=0.029, Tukey’s, hour 2: p=0.04, N=7 LPS, N=6 saline). (**E**) Pups housed with (D+) or without (D-) dam for 4 hrs before open field testing. (**F**) Representative pup locomotion traces during open field (purple-to-yellow, time elapsed). (**G**) LPS D- pups were more immobile and traveled less than LPS D+ or saline pups (unpaired two-tailed Welch’s t-test with FDR correction, % time immobile: p=0.039; total distance: LPS D+ vs. LPS D- p=0.01, LPS D+ vs Saline D- p=0.06). (H) LPS D+ juveniles traveled more than LPS D- juveniles (two-way ANOVA, treatment, p=0.00003; dam: p=0.14; treatment × dam, p=0.002; unpaired two-tailed Student’s t-test, area under curve p=0.02, slope p=0.004, N=3 LPS D+, N=4 LPS D-, N=2 saline D+, N=4 saline D-). (I) Dams were tested three hours post-injection in three-chambered assay. (**J**) Representative paths (top) and heatmaps (bottom) of dam movement. (**K-L**) Dams preferred LPS-injected pups in familiar conditions (paired two-tailed Student’s t-test, familiar: p=0.045, N=8; unfamiliar: p=0.53, N=6; control: p=0.68, N=4). Sick pup preference defined as Time LPS – Time Saline) / (Time LPS + Time Saline, for familiar, unfamiliar, and saline controls (one-sample two-tailed t-test, familiar: p=0.013, unfamiliar: p=0.187, control: p=0.66; unpaired two-tailed Student’s t-test, familiar vs. unfamiliar: p=0.01, N=8 familiar, N=8 unfamiliar, N=4 control. (**M**) Dams tested in the dark with pups present, or in standard lighting with chemosensory cues collected from sick or healthy pups (live animals absent). (**N-O**) Dams showed no preference in darkness but preferred healthy over sick cues (paired two-tailed Student’s t-test, no preference in dark: p=0.59, N=7; preference for healthy over sick chemosensory cues: p=0.003, N=9). Preference scores (one-sample two-tailed t-test, chemosensory: p=0.0006, dark: p=0.6). Chemosensory cues were aversive compared to familiar pups (Kruskal-Wallis with Dunn’s correction, p=0.001). Dashed line indicates zero preference. Data are mean±SEM.

LPS-injected pups had lower body weight and food consumption over the 48-hour period (**Fig. 1B**; change in weight: LPS: −2.0±0.4 g, saline: −0.3±0.5 g, t=2.8, df=5.9, p=0.03; food consumption: LPS: 6.0±0.6 g, saline: 8.3±0.3 g, t=3.5, df=4.6, p=0.02; two-tailed Welch’s t-test, N=4 LPS, N=3-4 saline). LPS pups also exhibited a transient fever that lasted up to 4 hours (**Fig. 1C**; at hour 1, LPS: 37.3±0.3°C, saline: 36.5±0.1°C; at hour 2, LPS: 37.2±0.3°C, saline: 36.6±0.1°C; mixed effects REML model, χ2=6.2, df=1, CI [0.08 0.42], main effect of treatment: p=0.005; treatment × time: p=0.047, post-hoc Tukey’s multiple comparisons test, hour 1: CI [0.42, 1.4], p=0.0004; hour 2: CI [0.27, 1.2], p=0.003; N=8/group), consistent with previous work in adult mice^5^. Spontaneous behaviors of both animals in dam-pup dyads were also analyzed. Huddling, defined as when both mice are in direct physical contact with the dam positioned on or adjacent to the pup, was elevated 2 hours after LPS injection (**Fig. 1D**; at hour 2, LPS: 40.8±6.4 min, saline: 23.0±6.5 min; mixed effects REML model, main effect of time: F(4, 38)=3.027, p=0.029, post-hoc Tukey’s multiple comparisons; hour 0 vs. 2, CI [-62.94, −0.8767], p=0.04, LPS N=7, saline N=6). This effect was not observed in dams paired with saline-injected pups. Both groups showed a modest increase in huddling during the first hour post-injection, likely reflecting a transient non-specific response to the injection.

We next asked whether the presence of the dam confers any functional benefit to the sick juvenile. We used locomotion as an index of health and recovery from sickness. Pups were injected with LPS or saline and housed either with or without a dam for 4 hours (**Fig. 1E**). Pups were then individually tested in an open field test, where they were able to roam freely for 30 minutes (**Fig. 1F**). LPS-injected pups housed with a dam (LPS D+) showed improved mobility relative to LPS pups housed without a dam (LPS D-) (**Fig. 1G**; top, time immobile LPS D+: 94.3±0.9%, N=3; LPS D-: 99.7±0.1%, N=5; saline D+: 93.0±0.2%, N=2; saline D-: 92.7±0.8%, N=4; unpaired two-tailed Welch’s t-test with Benjamini-Hochberg FDR correction, t=−5, p=0.04). Total movement and mean velocity of LPS-injected juveniles co-housed with a dam were comparable to distances of saline-injected pups (**Fig. 1G,S1**; bottom, distance traveled LPS D+: 15.5±1.2 m, LPS D-: 4.4±0.8 m, saline D+: 18.8±0.6 m, saline D-: 25.9±2.8 m, unpaired two-tailed Welch’s t-test with Benjamini-Hochberg FDR correction, LPS D+ vs. LPS D-, t=6, p=0.0098, LPS D+ vs saline D-, t=−3, p=0.06). These results show that presence of the dam accelerated locomotor recovery in LPS-injected pups (**Fig. 1H**; cumulative distance: two-way ANOVA, main effect of treatment: F=50.3, p=0.00003; dam: F=2.5, p=0.14; treatment × dam interaction: F=16.7, p=0.002; AUC (1e6 m·min): LPS D+: 0.74±0.1, LPS D-: 0.22±0.05, saline D+: 0.87±0.02, saline D-: 1.2±0.1, unpaired two-tailed Welch’s t-test, LPS D+ vs. LPS D-, t=4.3, p=0.02; slope: LPS D+: 1.7±0.1, LPS D-: 0.5±0.08, saline D+: 2.1±0.1, saline D-: 2.90±0.3, unpaired two-tailed Welch’s t-test, LPS D+ vs. LPS D-, t=7, p=0.004).

While the increase in huddling indicated that dams might alter their behavior toward sick pups, it remained unclear whether this indicated an active approach and choice by the dam or was instead due to incidental proximity. To ask if dams would actively seek out sick pups, dams were tested in a three-chamber preference test, with one chamber containing a familiar LPS-injected juvenile and the other chamber containing a saline-injected juvenile (**Fig. 1I**). Dams showed a significant preference for the chamber containing the familiar LPS-injected pup (**Fig. 1K,L**; time in chamber: LPS: 50.9±4.6%, saline: 33.3±4.1%, paired two-tailed Student’s t-test, t=2.425, df=7, p=0.046, N=8; sick pup preference: familiar: 0.2±0.07, one-sample two-tailed t-test: t=3.302, df=7, p=0.01). No preference was observed when tested with unfamiliar pups or when both stimulus pups were saline-injected (**Fig. 1J-L**; time in chamber, paired two-tailed Student’s t-test: unfamiliar: LPS: 40.8±3.6%, saline: 45.5±3.8%, t=0.65, df=7, p=0.53, N=8; control left: 39.8±3.4%, right: 42.4±2.7%, t=0.46, df=3, p=0.68, N=4; sick pup preference, one-sample two-tailed t-test: unfamiliar: −0.05±0.08, t=0.64, df=7, p=0.19, control: −0.03±0.07, t=0.49, df=3, p=0.66; unpaired two-tailed Student’s t-test, familiar vs. unfamiliar: t=2.617, df=14, p=0.02). Thus, dams can sense sickness in juveniles, showing no preference for unfamiliar animals but approaching familiar sick pups.

We next sought to test which sensory modalities might be important for sickness detection. In the three-chamber assay, dams could not physically contact juveniles prior to the chamber entry decision, ruling out somatosensory cues. We measured ultrasonic vocalizations made by LPS-injected and saline-injected P14 juveniles but found no difference in call rates or acoustic features (**Fig. S2**). This suggests that dams might rely on visual or chemosensory cues to assess health status. We tested a separate cohort of dams in the three-chamber assay either in the dark to test the necessity of visual cues, or with only bedding to assess sufficiency of chemosensory cues (**Fig. 1M**). Testing dams under infrared illumination led to reduced sick pup preference, showing that visual cues are important for sick pup approach (**Fig. 1N**; time in chamber, paired two-tailed Student’s t-test: LPS: 37±3.9%, saline: 42±4%, t=0.57, df=6, p=0.59, N=7; sick pup preference, one-sample two-tailed t-test: −0.05±0.09, t=0.60, df=6, p=0.57). In contrast, dams tested with used bedding alone actively avoided odor associated with LPS-injected pups, even when that odor originated from familiar pups (**Fig. 1N,O**; time in chamber, paired two-tailed Student’s t-test: LPS: 30±2.7%, saline: 47±3.7%, t=3.9, df=8, p=0.003, N=9; sick pup preference, one-sample two-tailed t-test: −0.18±0.03, t=6.0, df=8, p=0.0003; Kruskal-Wallis with Dunn’s correction, familiar vs. bedding: Z=3.4, p=0.001, familiar vs. dark: Z=2.2, p=0.06). This dissociation reveals that chemosensation is sufficient for detection of the sick state in juveniles, but in the absence of other pup-derived cues, this signal is aversive.

Previous studies indicate that the central oxytocin system enables empathy and helping behavior in rodents and humans^12,14,16,35–38^, and oxytocin neurons respond to social signals, such as social touch and pup distress calls^23,39^. We next asked how PVN oxytocin neurons might respond to pup sickness and dam behavioral choices. Dams housed with a sick pup showed elevated cFos expression in oxytocin neurons relative to dams that were housed with healthy pups, indicating that this population is engaged during sick pup interaction (**Fig. S3**). To resolve when this recruitment occurs, we implanted silicon probes with optical fibers into the PVN of freely behaving dams during the three-chamber preference test (**Fig. 2A**). We used Flp-dependent calcium translocating channelrhodopsin (CatCh) in Oxt-Flp mice to optogenetically identify oxytocin neurons at the end of each recording session. Single units with significant photo-evoked responses were classified as oxytocin neurons and non-responsive units were classified as ‘unIDd’ (**Fig. 2B**).

**Fig. 2.**
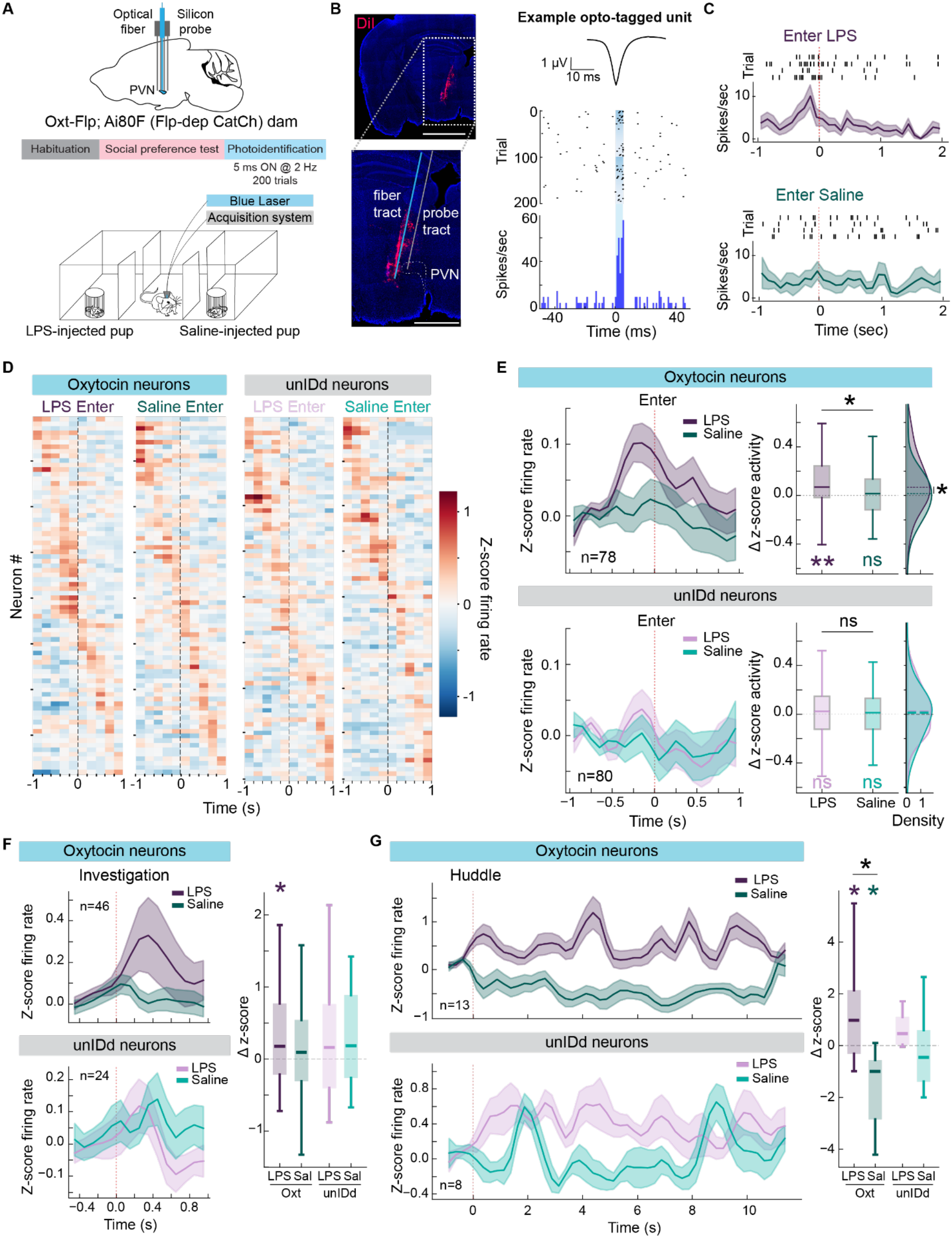
Oxytocin neurons exhibit anticipatory activity before approaching sick pup. (**A**) Oxt-Flp;Ai80F dams were implanted with 32- or 64-channel silicon probe and optic fiber in PVN for optogenetic tagging of oxytocin neurons during three-chamber assay. (**B**) Left, histology showing DiI on fiber tract with probe location marked. Top scale bar: 1 mm; bottom, 500 µm. Right, example optically tagged oxytocin neuron, showing spike waveform (top), raster of spiking activity across 200 trials of light stimulation at increasing power (20 trials/power level, twice), and light-evoked response profile. (**C**) Single oxytocin neuron responses aligned to chamber entry (time: 0 s) for LPS (top) and saline (bottom). Rasters (top) of example trials and PSTHs of firing rate (Hz, 100 ms bins, bottom) are shown across −1.0 to +2.0 s. (**D**) Population heatmaps of baseline z-scored firing rates of oxytocin neurons (left) and unIDd neurons (right) aligned to LPS or saline chamber entry (−1.0 to +1.0 s; baseline: −2.0 to −1.0 s pre-entry). Neurons (rows) ordered by peak z-score across −1.0 to +1.0 s in 200 ms bins. (**E**) Left, population average z-scored firing rates aligned to entry for oxytocin (top) and unIDd neurons (bottom), for LPS and saline conditions (−2.0 to −1.0 s baseline; −1.0 to +1.0 s; 100 ms bin size). Right, boxplots and histograms of change in z-scored firing rate (oxytocin units with LPS pups: p=0.00005, oxytocin units with saline pups: p=0.69, unIDd units with LPS pups: p=0.29, unIDd units with saline pups: p=0.75, one-sample two-tailed t-test; oxytocin units LPS vs. saline: p=0.01, unIDd units LPS vs. saline: p=0.46, Wilcoxon signed-rank; firing rate distributions comparing baseline and anticipatory period, oxytocin units: D=0.26, p=0.03, unIDd: D=0.1, p=0.83, Kolmogorov-Smirnov test, FDR correction, n=78 oxytocin units, n=80 unIDd units, for 6 sessions in N=4 mice). (**F**) Population PSTHs of baseline z-scored firing rate for oxytocin neurons (top) and unIDd neurons (bottom) aligned to investigation (−0.5 to +1 s, 100 ms bins; baseline: −1 to −0.1 s). n=46 oxytocin neurons, n=24 unIDd neurons. (**G**) Population PSTHs aligned to huddling onset (−1 to +11.5 s, 250 ms bins; baseline: −1 to −0.1 s) for oxytocin neurons (top) and unIDd neurons (bottom). Two-tailed Mann Whitney U, FDR corrected, p=0.0016. n=13 oxytocin neurons, n=8 unIDd neurons. LPS, purple and pink; saline, green and teal. Data are mean±SEM or median [IQR].

Oxytocin neuron activity preceded dam entry into the chamber containing the sick pup (**Fig. 2C-E**). This increase in activity occurred ∼500 ms before the choice for chamber entry (**Fig. 2E**; delta median [IQR]: LPS=0.14 z-scored firing [0.03], saline= 0.04 z-scored firing [0.03], two-tailed Wilcoxon signed rank: LPS, W=653, r=0.21, p=0.00005; saline, W=1279, r=0.42, p=0.69; LPS v Sal, W=1026, r=0.33, p=0.01; Kolmogorov-Smirnov test, FDR correction, D=0.26, p=0.03, n=78 optically-tagged oxytocin neurons). Oxytocin unit firing was selective for the choice to interact with LPS-injected juveniles, as it was not present before entry into the saline chamber, during chamber exit, or chamber entry in habituation sessions conducted without pups present (**Fig. S4 A,B**). This anticipatory change in firing activity was not observed in unIDd units (**Fig. 2E**; bottom; delta median [IQR]: LPS=0.03 z-scored firing [0.02], saline=0.02 z-scored firing [0.03]; two-tailed Wilcoxon signed rank, LPS, W=1189, r=0.39, p=0.29; saline, W=1347, r=0.44, p=0.75; LPS v Sal, W=1341, r=0.46, p=0.46; Kolmogorov-Smirnov test, FDR correction, D=0.1, p=0.83, n=80 neurons). Baseline firing rates did not differ between LPS and saline conditions for oxytocin or unIDd neurons (**Fig. S4 C,D**; oxytocin median [IQR]: LPS, 4.5 Hz [10.2 Hz]; saline, 5.1 Hz [13.7 Hz], Kolmogorov-Smirnov test, p=0.2; unIDd: LPS: 5.07 Hz [12.9 Hz], saline: 5.8 Hz [11.1 Hz], p=0.92). Sensory cues related to LPS-induced sickness did not elicit clear anticipatory responses (**Fig. S5**). We conclude that the increased activity reflects a specific predictive signal tied to the health status or needs of specific individuals rather than a general arousal or approach response.

We also recorded from optically tagged oxytocin neurons in dams during spontaneous interactions including investigation and huddling with LPS- or saline-injected pups. During investigation bouts, defined as direct nose contact including ano-genital and nose-to-nose sniffing, oxytocin neurons transiently increased firing for the first ∼500 ms of investigation of sick pups, returning to baseline within a second (**Fig. 2F**; Δ z-score, Wilcoxon with FDR correction comparing baseline vs. during behavior, LPS, 0.24 z-scored firing [0.95], W=287, p=0.02; saline, 0.09 z-scored firing [0.82], W=402, p=0.13). unIDd neurons showed no difference for investigation of saline or LPS-injected pups (Δ z-score: LPS, 0.16 z-scored firing [1.1], W=95, p=0.1; saline, 0.19 z-scored firing [1.1], W=80, p=0.1). Oxytocin neurons but not unIDd neurons increased activity during huddling with an LPS-injected pup but decreased activity with a saline-injected pup (**Fig. 2G**; Δ z-score, Wilcoxon with FDR correction comparing baseline vs. during behavior, Oxt: LPS=0.98 z-scored firing [2.36], W=17, p=0.048, saline=−0.99 z-scored firing [2.2], W=1, p=0.002; two-tailed Mann Whitney U, FDR corrected: U=140, p=0.002; unIDd: LPS=0.46 z-scored firing [0.97], W=2, p=0.47, saline=−0.45 z-scored firing [1.9], W=11, p=0.69, two-tailed Mann Whitney U, FDR corrected, U=40, p=0.19). This decrease in oxytocin activity during huddling with saline-injected juveniles was surprising, as oxytocin neurons are activated by social touch between adults^23^. Thus, responses to juveniles might differ from interactions with adults in maternal dams.

Examining the distribution of anticipatory responses from −0.5 to 0 seconds before chamber entry revealed that the majority of oxytocin neurons increased firing rate during this window: 33% of oxytocin neurons showed LPS-selective anticipatory ramping, 36% ramped before both LPS and saline entries, 18% showed saline-selective ramping, and 13% showed no modulation (**Fig. 3A**; Fisher’s exact test, OR=1.86, p=0.047, n=78 optically-tagged oxytocin units). Thus, more oxytocin neurons anticipated approach to sick pups relative to healthy pups, though a comparable fraction responded before entry into either chamber.

**Fig. 3.**
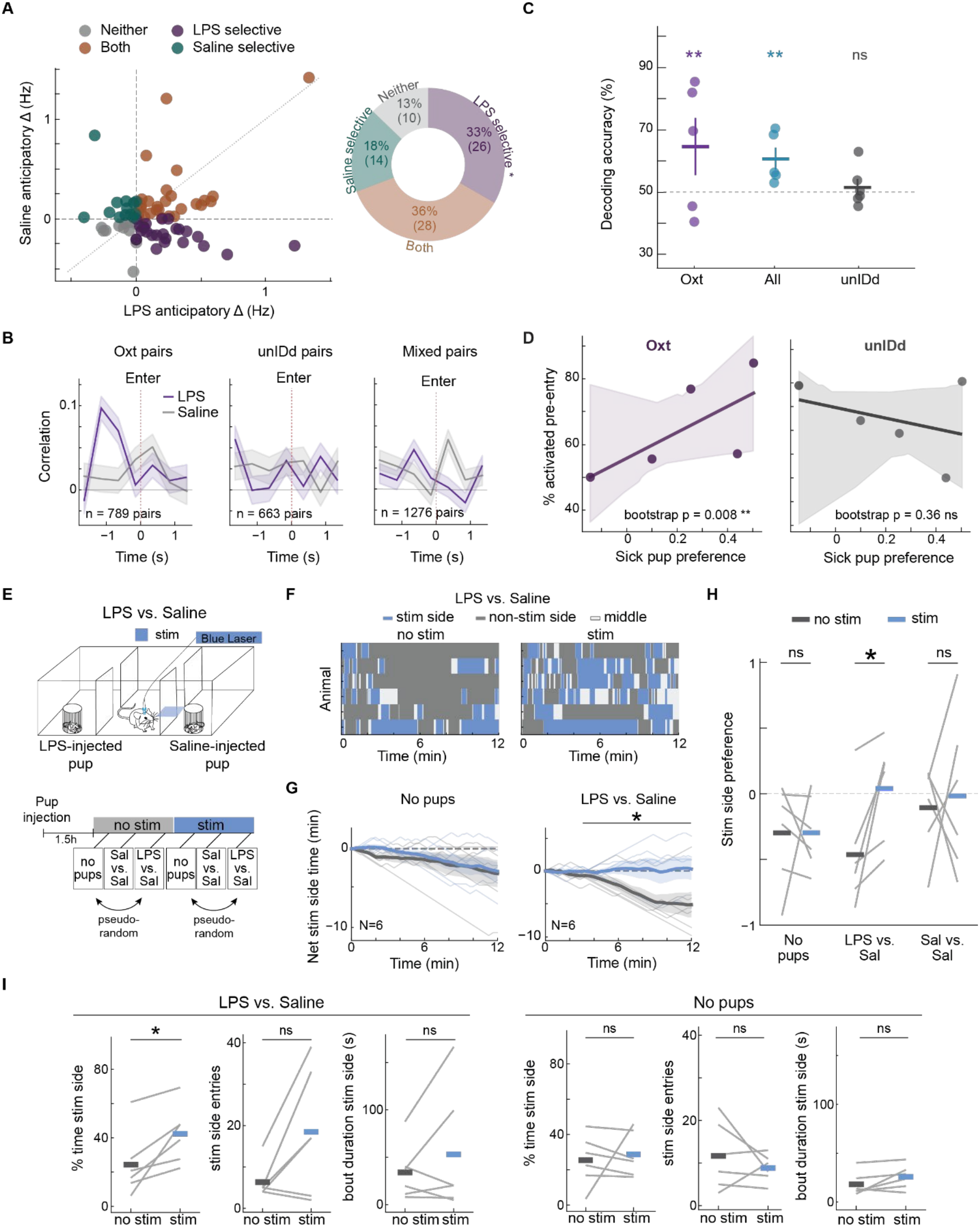
Oxytocin neuron activity predicts sick pup preference on single trials. (**A**) Anticipatory firing rate change of oxytocin neurons during trials with LPS-injected vs. saline-injected juveniles. Anticipatory change defined as mean firing rate during pre-entry window (−0.5 to 0 s relative to chamber entry) minus baseline firing rate (−1.0 to −0.51 s relative to chamber entry). Units with positive change on LPS trials only are classified as ‘LPS-selective’ (purple); those with positive change on saline trials only as ‘saline-selective’ (teal); those exceeding threshold on both as ‘both’ (brown); and those below threshold on both as ‘neither’ (gray). LPS-selective units were more prevalent than saline-selective (LPS-selective: 33%, saline-selective: 18%; Fisher’s exact test, p=0.047). (**B**) Time-resolved pairwise correlations across oxytocin–oxytocin, unIDd–unIDd, and mixed (oxytocin–unIDd) unit pairs, computed in sliding windows (700 ms window, 500 ms step) aligned to chamber entry (t=0) as Pearson r between trial-averaged firing rate profiles. Shaded region, mean±SEM; vertical dashed line, chamber entry. (**C**) Decoding accuracy for predicting upcoming chamber choice (LPS-injected vs. saline-injected juvenile) from anticipatory population activity (−0.5 to 0 s), for oxytocin neurons, all units pooled, unIDd units. Each symbol represents one session; horizontal bar, error bars are mean ± SEM. Dashed line indicates chance (0.5). Each population assessed for above-chance decoding against null distribution permutation (10,000 permutations; oxytocin units: p<0.0001; all units: p=0.002; unIDd units: p=0.112). (**D**) Relation between sick pup preference and fraction of oxytocin neurons (left) or unIDd neurons (right) per session with positive anticipatory firing rate change. Each symbol represents one session; line is least-squares regression for visualization (Spearman correlation with one-sided bootstrapped 95% confidence interval shaded; oxytocin neurons: r_s_=0.9, bootstrap, p=0.008, 95% CI [0.11, 1]; unIDd neurons: r_s_=0.0, bootstrap, p=0.36, 95% CI [-1, 1]). (**E**) Dams expressing ChR2 in oxytocin neurons were implanted bilaterally with fibers over the PVN and tested with empty cups (no pup), with two saline-injected pups, or with an LPS- vs. a saline-injected pup. The stim side was the same across both trial types and matched the saline pup side from the LPS vs. sal trial. (**F**) Chamber occupancy for each dam during LPS vs. saline trials without (left) and with (right) stimulation (blue, stim side; gray, non-stim side; white, middle). For stim trials, stim side chamber had stimulation at chamber entry while non-stim side did not. (**G**) Cumulative net time on the stim side (stim side minus non-stim side) across trials without pups (left) and with an LPS-injected vs. a saline-injected pup (right), for no stim (gray) and stim (blue) trials. Thin lines show individual dams and thick lines show mean±SEM. Positive values indicate more time on the stim side. Stimulation did not significantly change net stim side time without pups present but did with LPS vs. saline pups (p=0.03, paired two-sided Wilcoxon). (**H**) Stim side preference index for no stim (gray) and stim (blue) trials. Stimulation shifted preference toward the stim side with LPS vs. saline pups, but not without pups or with two saline-injected pups (paired two-sided Wilcoxon, no pups: p=0.8, LPS vs. Sal: p=0.03, Sal vs. Sal: p=1.0; N=6 dams/condition). (**I**) % time stim side (left), stim side entries (middle), and mean stim side bout duration (right) for LPS vs. Saline trials and for trials without pups. With LPS vs. saline pups, stimulation increased % time on the stim side but did not significantly change entries or bout duration (two-sided Wilcoxon, % time stim: p=0.03, entries: p=0.2, bout duration: p=0.7). Without pups, stimulation did not significantly change any of these measures (% time stim: p=0.4, entries: p=0.4, bout duration: p=0.09). Data are mean±SEM.

To examine whether the anticipatory signal reflects coordinated population dynamics, we computed pairwise spike train correlations across the anticipatory window. Oxytocin neuron pairs showed increased firing rate correlation before entry towards the LPS-injected juvenile relative to saline-injected pups, while unIDd pairs showed no condition-dependent change in pairwise correlations (**Fig. 3C**).

We next asked if the anticipatory population signal could be used to predict upcoming behavioral choice of the recorded dam on individual trials. To test this, we trained a linear support vector machine to classify chamber entries towards either LPS-injected or saline-injected juveniles, using pre-entry firing rates across the oxytocin population (−0.5 to 0 s relative to entry). Decoding was performed independently per session using stratified 5-fold cross-validation and aggregated across sessions (**Fig. S6**). We compared decoding with oxytocin neurons to decoding using all recorded units or using only the unIDd population. Decoding was above chance performance for the oxytocin population (**Fig. 3B**; decoding juvenile state using just oxytocin neurons, ‘Oxt’: 69.1±9.2%, permutation test, p<0.0001), with lower accuracy using all units (**Fig. 3B**; decoding state with all units, ‘All’: 65.3±3.6%, p=0.002), and did not differ from chance for the unIDd units (**Fig. 3B**; ‘unIDd’: 56.1±2.5%, p=0.11). The pattern of anticipatory oxytocin firing carries sufficient information to predict maternal choice at the level of individual trials, while unIDd neurons contribute noise rather than additional signal.

We examined if the strength of the anticipatory signal tracked behavior. Across sessions, the fraction of oxytocin neurons with LPS-selective modulation scaled with the dam’s preference for the sick pup chamber (**Fig. 3D**; left; Spearman r_s_=0.9, p=0.037; one-sided bootstrap p=0.008, 95% CI [0.111, 1], n=5 sessions). In contrast, unIDd neurons showed no such relationship (**Fig. 3D**, right; Spearman r_s_=0.0; one-sided bootstrap p=0.36, 95% CI [-1,1], n=5 sessions).

We next tested whether activating oxytocin neurons before a social interaction is sufficient to inform approach. Because oxytocin neurons ramped before entry into the sick pup chamber, we reasoned that driving this population before entry into the healthy pup chamber might shift approach toward the healthy pup. Dams expressing channelrhodopsin in oxytocin neurons were implanted bilaterally with optic fibers over the PVN. Closed-loop tracking optogenetic stimulation as dams approached a chamber opening, so that light preceded entry (**Fig. 3E**). In trials with an LPS- and a saline-injected pup, light was delivered only on approach to the saline pup chamber.

To track how preference developed over the session, we measured the running difference in time spent on the stimulated versus the unstimulated side, where positive values indicate the stimulated side and negative the unstimulated. Without stimulation (‘no stim’), dams moved progressively toward the sick pup (**Fig. 3G**). Stimulated dams (‘stim’) instead divided their time evenly between the two pups, a difference that emerged within the first 5 minutes of the trial (**Fig. 3F,G**; no stim: −5.1±1.9 min, stim:0.3±1.7 min by end of trial, paired two-sided Wilcoxon, p=0.03, N=6 dams). Stimulation removed the bias toward the sick pup (**Fig. 3H**; no stim=−0.5±0.2, stim=0.04±0.2, 95% CI [0.2,0.8], paired two-sided Wilcoxon, p=0.03, N=6 dams). Stimulation raised the time dams spent with the healthy pup from 24.3±7.9% to 42.3±6.9% (paired two-sided Wilcoxon, p=0.03), while entry number and mean bout length did not change significantly (entry number, no stim: 6.3±1.7 entries, stim: 18.5±6.2 entries, paired two-sided Wilcoxon, p=0.2; bout duration, no stim: 34.0±12.0 sec, stim: 53.1±26.8 sec, paired two-sided Wilcoxon, p=0.7). Stimulation had no effect when both cups were empty or if both pups were healthy (**Fig. 3G,H,S5**; net stim side time: no stim=−3.2±1.7 min, stim=−2.9±1.2 min, p=0.4; stim side preference: empty, no stim=−0.3±0.2, stim=−0.3±0.1, p=0.4; saline vs. saline, no stim=−0.1±0.1, stim=−0.02±0.2, p=1.0; empty, % time: no stim=25.4±5.9%, stim=28.7±5.1%, p=0.4; entry number: no stim=11.7±3.2 entries, stim=8.8±1.3 entries, p=0.4, bout duration: no stim=18.1±4.9 sec, stim=25.8±4.9 sec, p=0.09, paired two-sided Wilcoxon).

Thus, activating oxytocin neurons prior to an interaction abolishes sick pup preference and does not generate place preference on its own. These data also support the hypothesis that oxytocin provides a form of social salience signal as opposed to being generally pro-social. Investigation time was increased when the pup on the stimulation side was paired with an LPS pup on the other side, necessitating more maternal investigation to determine the health status of the saline pup. If optogenetic stimulation occurred when both pups were injected with saline, there was no change in investigation time or side preference, demonstrating that oxytocin does not also induce a social preference for the stimulated pup.

We next asked whether individual sensory cues associated with sickness drive responses in oxytocin and unIDd neurons. Dams were tested with pups in a sealed jar, a transparent barrier that preserved visual access while limiting chemosensory and tactile information, and separately with chemosensory cues alone. Neither condition produced anticipatory responses in either population **(Fig. 4A,B**).

**Fig. 4.**
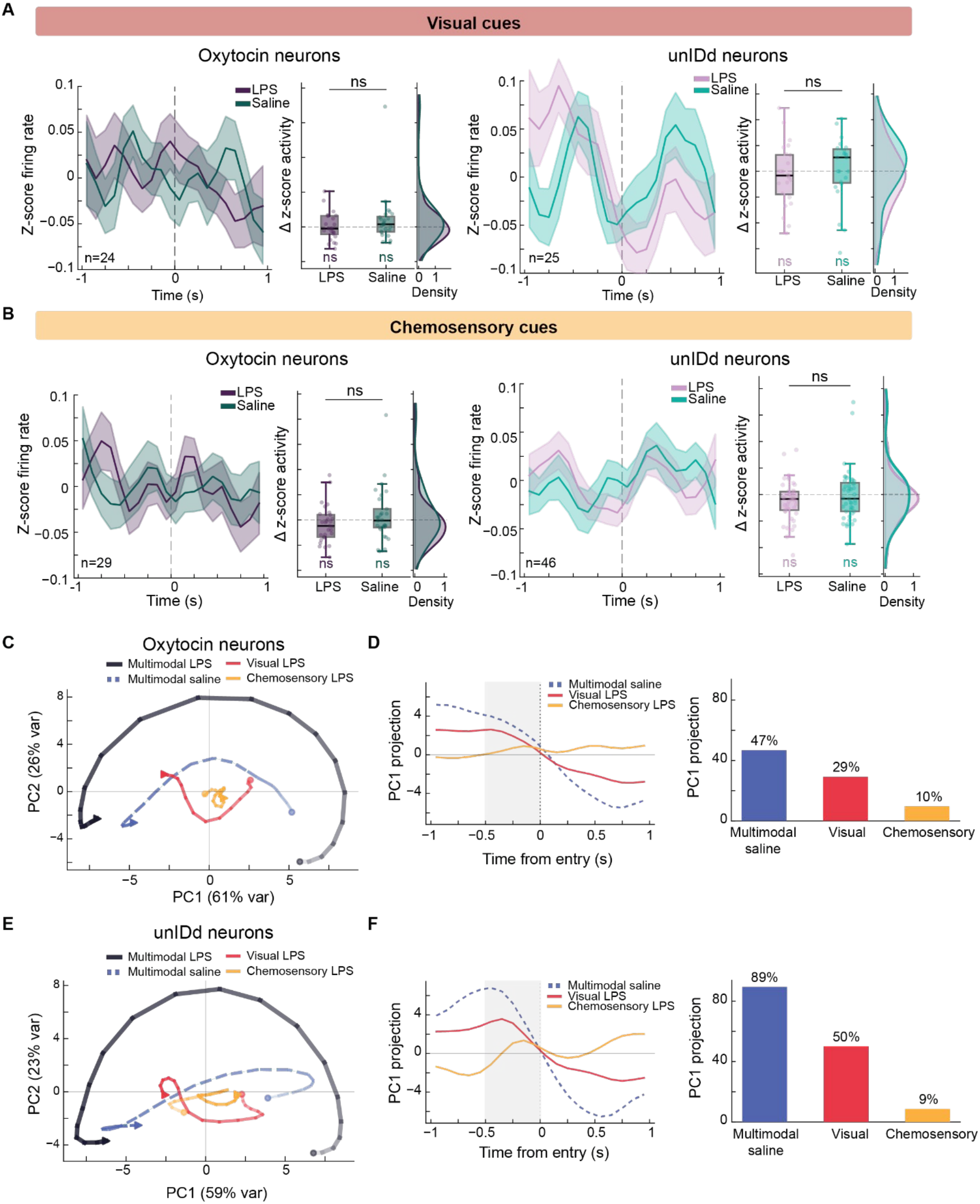
Single sensory modalities fail to recruit multimodal population dynamics. (**A**) Visual cue trials in which a transparent barrier preserved visual access to the pup. Population PSTHs aligned to chamber entry (time=0 sec, dashed line) for transparent barrier trials, shown for oxytocin neurons (left) and unIDd neurons (right), across the analysis window (−1 to +1 sec). Each panel includes boxplot and histogram of the per neuron change in z-scored firing rate from baseline to the anticipatory window (delta z-score), shown separately for LPS and saline conditions. (**B**) Same as (A) for chemosensory cue trials, in which soiled bedding was presented in the absence of a pup. (**C**) Population trajectories in PC space (PC1 vs. PC2) for oxytocin neurons across all four conditions: multimodal LPS, multimodal saline, visual LPS, and chemosensory LPS. The PC space was defined by multimodal LPS trials; all other conditions were projected into this space. (**D**) PC1 projection over time for oxytocin neurons for each condition, with the anticipatory window shaded (left). Mean PC1 projection during the anticipatory window expressed as a percentage of the multimodal LPS reference, for each projected condition (right). (**E**) Same as (**C**) for unIDd neurons. (**F**) Same as (**D**) for unIDd neurons. PC1 explained 60.9% and 58.7% of population variance for oxytocin and unIDd neurons, respectively.

To compare population dynamics across conditions, we built a principal component space from multimodal LPS trials and projected the remaining conditions into that space without refitting. PC1 captured most of the variance in both populations (**Fig. 4C-F**; oxytocin 60.9%, unIDd 58.7%), reflecting a dominant and consistent mode of population activity. Restricting sensory access reduced engagement of this subspace in both populations. Relative to the full social context (multimodal) LPS reference, visual LPS reached 29% and chemosensory LPS 10% of the PC1 projection in oxytocin neurons during the anticipatory window, and 50% and 9% in unIDd neurons. Chemosensory cues alone therefore failed to engage the multimodal subspace in either cell type.

The two populations diverged on pup health status rather than on sensory modality. A full multimodal stimulus with a healthy pup recruited 47% of the multimodal LPS projection in oxytocin neurons but 89% in unIDd neurons. UnIDd neurons thus engaged similar population geometry whether the pup was sick or healthy, while oxytocin neurons engaged the multimodal subspace far more strongly for a sick pup. Together with the loss of engagement under either restricted modality, this is consistent with anticipatory oxytocin recruitment tracking the full social encounter rather than any single sensory channel.

Finally, we wondered which specific oxytocin neurons were sensitive to pup state and important for maternal caregiving choice. We focused on determining the contributions of the two main oxytocin neuron subtypes, Parvo OT and Magno OT. We leveraged recent molecular, anatomical, and electrophysiological profiling of these cells^32,33^ to generate intersectional transgenic mice that allow Parvo OT and Magno OT neurons to be independently targeted based on mRNA enrichment differences (**Fig. 5A**). To visualize both populations simultaneously and confirm subtype identity, these mouse lines were crossed with the FLTG reporter line expressing green fluorescent protein (GFP) when both Flp and Cre are present or tdTomato when Flp is present, but Cre is absent. In Calb1-Cre;Oxt-Flp;FLTG mice, Magno OT neurons are GFP+ and the remaining oxytocin neurons, predominantly Parvo OT, appear as tdTomato+. This dual-color strategy allows both populations to be assessed within the same tissue section, providing an internal reference for anatomical comparisons. Oxytocin neurons have been reported to have differential distribution along the anterior-posterior axis of the PVN^24,40^. We confirmed that Magno OT neurons (GFP+) were enriched in anterior PVN while Parvo OT (tdTomato+) cells were enriched posteriorly (**Fig. 5B**).

**Fig. 5.**
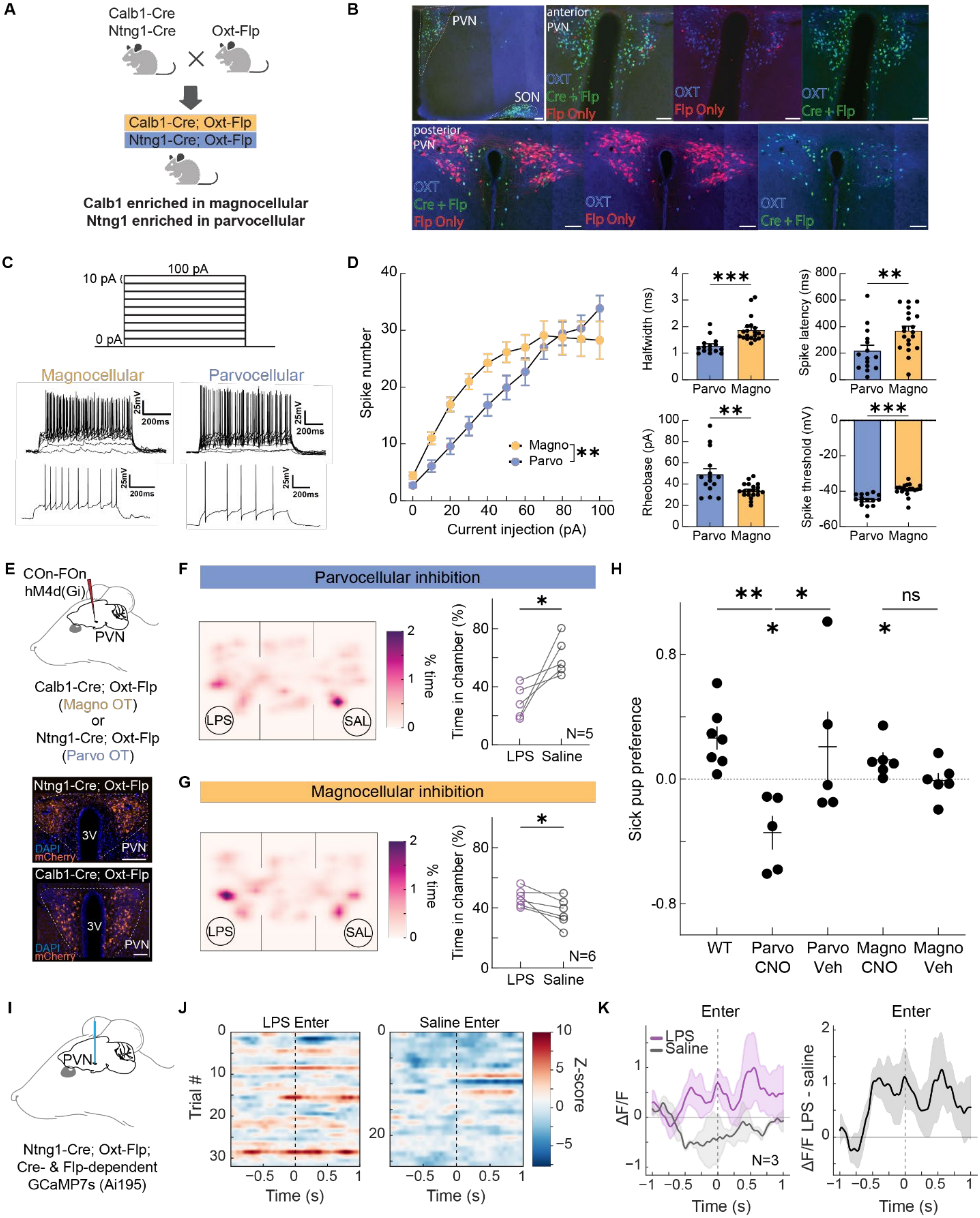
Parvo OT neurons specifically are required for sick pup approach. (**A**) Transgenic approach. Calb1 enriched in magnocellular (Magno) and Ntng1 enriched in parvocellular (Parvo). (**B**) Anatomical distribution in Calb1-Cre; Oxt-Flp; Oxt-Flp mouse. PVN and SON shown. Anterior PVN (top) and posterior PVN (bottom) with oxytocin (blue), Flp only (red) and Cre and Flp (green) (top). (**C**) Example traces of whole-cell current clamp recordings from PVN in mice with tdTomato-labeled Calb1-Cre;Oxt-Flp (left) and Ntng1-Cre; Oxt-Flp (right). (**D**) Electrophysiological properties of Parvo OT and Magno OT neurons comparing excitability, half-width, spike latency, rheobase, and spike threshold. (**E**) Viral strategy for chemogenetic inhibition of oxytocin neuron subtypes (top) with representative viral expression; PVN delineated by white outline (bottom). (**F-G**) Representative heatmap of % time spent in each chamber (white-to-purple colorbar, left) and proportion of time spent in chamber with LPS- or saline-injected pups (right) following parvocellular (paired two-tailed Student’s t-test, p=0.038, N=5 mice) or magnocellular (paired two-tailed Student’s t-test, p=0.034, N=6 mice) oxytocin neuron inhibition. (**H**) Sick pup preference scores for wild-type controls, Parvo OT CNO, Parvo OT vehicle, Magno OT CNO, and Magno OT vehicle groups. Parvo OT but not Magno OT animals treated with CNO had significantly reduced sick pup preference relative to vehicle controls and wild-type animals (one-sample two-tailed t-test vs. zero, Parvo CNO: p=0.03, Magno CNO: p=0.047; paired two-tailed Student’s t-test, Parvo CNO versus Parvo Veh: p=0.02, Magno CNO versus Magno Veh: p=0.13; unpaired two-tailed Student’s t-test, wild-type versus Parvo CNO: p=0.002, Bonferroni correction). (**I**) Experimental schematic of fiber photometry recordings. Ntng1-Cre;Oxt-Flp;Ai195 mice expressing Cre- and Flp-dependent GCaMP7s were implanted with an optic fiber over the PVN. (**J**) Trial-by-trial heatmaps of z-scored ΔF/F aligned to chamber entry (−1 to +1 s) for LPS (left) and saline (right) conditions, with trial number on the y-axis. (**K**) Average ΔF/F across all trials aligned to chamber entry (−1 to +1 s), shown for LPS (magenta) and saline (gray) conditions (left). Difference trace (LPS minus saline ΔF/F, right) highlights an anticipatory increase peaking at approximately −0.5 s before entry. N=3 mice. Data are mean±SEM.

Magno OT and Parvo OT neurons also differ in their intrinsic electrophysiological properties^33,41–43^. We made current-clamp recordings from Magno OT and Parvo OT neurons in PVN brain slices, confirming that our lines match the reported electrophysiological properties of both subtypes, and confirmed that Parvo OT neurons exhibited lower intrinsic excitability (**Fig. 5C,D**; two-way ANOVA, current x cell type interaction: F(10, 351)=2.3, p=0.01, cell type: F(1,351)=12.7, p=0.0004), shorter halfwidth (Parvo, 1.3±0.08 ms, n=15 cells; Magno, 1.9±0.1 ms, n=20 cells; unpaired two-tailed Student’s t-test, t=4.3, df=33, p=0.0001), shorter spike latency (Parvo, 218.5± 42.0 ms, n=15; Magno, 369.5±33.9 ms, n=20; unpaired two-tailed Student’s t-test, t=2.8, df=33, p=0.008), higher rheobase (Parvo, 49.3±5.2 pA, n=15; Magno, 33.8±1.5 pA, n=20; unpaired two-tailed Student’s t-test, t=3.2, df=33, p=0.003), and reduced spike threshold (Parvo, −45.0±0.9 mV, n=15; Magno, −39.1±0.7 mV, n=20; unpaired two-tailed Student’s t-test, t=5.1, df=33, p<0.0001) relative to Magno OT neurons.

To determine the functional role of these subtypes, we chemogenetically inactivated each subtype using an intersectional Cre- and Flp-dependent hM4D(Gi) virus injected into PVN (**Fig. 5E-H**). Silencing Parvo OT neurons had a striking effect on behavior. Following CNO administration, animals spent significantly less time in the LPS chamber and more time in the saline chamber (**Fig. 5F,H**; time in chamber: LPS, 29.5±5.1%, saline, 60.9±5.9%, paired two-tailed Student’s t-test, t=3.1, df=4, p=0.038, N=5; sick pup preference: Parvo CNO, −0.34±0.1, Parvo Veh, 0.2±0.2; one-sample two-tailed t-test, Parvo CNO, t=3.2, df=4, p=0.03, Parvo Veh, t=0.03, df=4, p=0.4). Parvo OT inhibition not only abolished sick pup preference but converted it into active avoidance (paired two-tailed Student’s t-test, Bonferroni corrected, Parvo CNO vs. Parvo Veh: t=8.5, df=3, p=0.02, WT vs. Parvo CNO: t=4.8, df=10, p=0.002). In contrast, Magno OT silencing left preference for the LPS-injected pup intact (**Fig. 5G,H**; time in chamber: LPS, 46.8±2.4%, saline, 37.2±3.8%, N=6; paired two-tailed Student’s t-test, t=2.9, df=5, p=0.03; sick pup preference: Magno CNO, 0.12±0.05, Magno Veh, −0.01±0.05, one-sample two-tailed t-test, Magno CNO, t=2.6, df=5, p=0.047, Magno Veh, t=0.21, df=5, p=0.84; paired two-tailed Student’s t-test, Bonferroni corrected, Magno CNO vs. Magno Veh: t=1.8, df=5, p=0.13). Thus, Parvo OT but not Magno OT neurons are necessary for sick pup approach. Lastly, we confirmed that Parvo OT neurons selectively responded to pups by performing photometry from this cell population (**Fig. 5I**). Parvo OT neurons showed anticipatory activity preceding LPS chamber entry (**Fig. 5J,K**), indicating that Parvo OT neurons provide the predictive oxytocin signal preceding sick pup approach.

## Discussion

A fundamental challenge in social neuroscience is understanding how animals detect and respond adaptively to the internal states of others. This capacity is central to theories of mind and empathy. Though often framed as a high-level cognitive ability, empathy can be separated into component processes amenable to study in non-human animals. Caregiving of sick offspring demands that parents approach and care for young who are emitting aversive cues, placing caregiving in direct conflict with self-protective avoidance. How the brain resolves this conflict in favor of caregiving is the central focus of this work.

The social salience hypothesis of oxytocin proposes that oxytocin does not uniformly promote prosocial behavior but instead amplifies the salience of social stimuli, facilitating both affiliative and aggressive responses depending on context^30^. Our findings are consistent with this hypothesis, and further show that oxytocin neurons act as a contextual gate enabling rapid decision-making based on sensory evidence on the order of hundreds of milliseconds. Stimulation of oxytocin neurons preceding chamber entry shifted approach only when a sick pup was present, with no effect with empty cups, and unexpectedly, none when both pups were healthy. The gate therefore appears to be engaged only in the presence of aversive social cues, not whenever a social target is available.

Our optically-tagged recordings revealed a predictive signal from a subset of oxytocin neurons that depended on the full multimodal social context. These results suggest that convergent input across sensory streams, arriving within the appropriate temporal window and internal state context, is required to engage the oxytocinergic system in suppressing aversion and permitting caregiving. Beyond the anticipatory signal, oxytocin neuron activity increased during huddling with a sick pup but decreased with a healthy juvenile. As dams begin to wean older pups, their baseline maternal motivation declines^45–47^, which may account for the selective engagement of oxytocin neurons during interactions with sick but not healthy juveniles.

Parvo OT neurons may regulate Magno OT neurons within the PVN^48^, which could account for why only Parvo OT silencing led to avoidance of sick pups. Oxytocin has been shown to locally inhibit corticotropin-releasing hormone (CRH) neurons, blunting hypothalamic-pituitary-adrenal axis activation under stressful conditions^49–54^. Our optically-tagged recordings revealed negligible recruitment of other PVN neurons, which would be consistent with such local inhibition. These observations raise the possibility that Parvo OT neurons gate approach behavior in part through intrahypothalamic interactions. The central amygdala is also a candidate target, where oxytocin release recruits local inhibitory neurons that suppress its output, attenuating defensive responses^18^ and supporting social buffering of fear^44^. A comparable mechanism could permit approach to a sick pup by suppressing avoidance of its aversive cues. Future studies will be required to determine how sensory inputs are routed to Parvo OT cells, how these responses are shaped by local circuit interactions, and how this activity leads to oxytocin release in target downstream areas to support caregiving and other social behaviors requiring accurate and rapid assessment of another individual’s state.

## Methods

### Animals

All procedures were approved under NYU Grossman School of Medicine Institutional Animal Care and Use Committee (IACUC) protocols in accordance with National Institutes of Health (NIH) guidelines.

Wild-type C57BL6/J mice were bred in house and weaned at 3 weeks of age. Calb1-IRES2-Cre-D mice (Strain #: 028532) were obtained from Jackson Laboratories, Ntng1-IRES-Cre mice were obtained from Richard Tsien (NYU) and Wang lab (MIT), and Oxt-2A-Flp mice were generated by Gul Dölen^55^. Cre- and Flp-dependent reporter, ChR2, FLTG, and GCaMP7s mice were generated and maintained by the Transgenic Mouse Core Facility at New York University.

Calb1-Cre and Ntng1-Cre mice were crossed with Oxt-Flp mice to generate heterozygous Calb1-Cre; Oxt-Flp or Ntng1-Cre; Oxt-Flp mice. These mice were used for chemogenetics and photometry experiments. These mice were also crossed with FLTG reporter lines with Cre-On/Flp-On tdTomato expression and Cre-Off/Flp-On GFP expression and with Ai65 for Cre-On/Flp-On tdTomato expression. They were also crossed with Ai195 Cre- and Flp-dependent GCaMP7s mice to generate triple transgenic heterozygous mice. Oxt-Flp mice were crossed with Ai80F Flp-dependent CatCh mice for in vivo extracellular recordings.

Female mice were dams who had at least one pregnancy and were housed with their own or foster pups. Dam were tested when pups were P14. All mice were maintained on 12:12h light dark cycle with food and water ad libitum. Genotyping was performed by the NYU Genotyping Core.

### Behavior: three-chambered preference tests

Dams were habituated for 20 minutes in custom-built acrylic three-chambered arena. Pups were injected with either LPS (1 mg/kg) or saline (equivalent volume). Dams were co-housed with pups in homecage for 2 hours prior to testing. Pups were placed in left or right chambers under a wire cup and dams freely roamed for 10 minutes. Time spent in each chamber was calculated using a combination of handscoring in Datavyu^56^ and tracking with EzTrack^57^. Sick pup preference was calculated: (Time _LPS_ – Time _Saline_)/(Time _LPS_ + Time _Saline_). For visual cues, the same protocol was followed but dams were tested in the dark with infrared lighting. To isolate chemosensory cues, pups were house individually in separate cages lined with paper towel for one hour prior to testing. Dams were then presented with the soiled paper towel in place of a live pup during the preference assay.

Chamber entry was determined as the video frame at which the animal’s nose crossed the opening of the wall leading to the chamber. Social interaction was determined as the video frame at which the animal’s nose was at the edge of the cup where the pup is located. For chemogenetics, dams received saline vehicle (i.p.) and tested in the three-chambered test after 40 minutes. Clozapine-N-oxide (CNO) (1 mg/kg, i.p.) was then administered 40-45 min before a second test.

### Behavior: longitudinal monitoring

A dam and a single pup were habituated for 24 hours in a plexiglass homecage prior to testing. Homecages were placed in a custom-designed control box. The pup was injected intraperitoneally with either LPS derived from E. coli (1 mg/kg, Sigma-Aldrich, L2630) or saline (same volume as LPS). Weight of pups, food and hydrogel consumption were measured. Video was recorded continuously for 48 hours. We characterized and compared maternal behaviors over the course of 48 hours using hand-scored annotations in Datavyu.

In a separate cohort, mice were anesthetized with 1% isofluorane and TP500 temperature transponders were implanted subcutaneously at the nape of the neck. Within 48 hours, half of the litter was injected with LPS (1 mg/kg) and the other half with saline (equivalent volume). Pups remained in the homecage with the dam while temperature was checked in replicates of three every thirty minutes. Replicates were averaged for final temperature reading.

Pup vocalizations were recorded using an Avisoft ultrasonic microphone and Avisoft SASLab software. Pups were injected with LPS or saline and placed in isolation for a 10-minute recording session 2 hours post-injection. Audio was sampled at 250 kHz. Calls were detected and quantified to obtain vocalization rate (calls/min) using DeepSqueak and manual curation.

### Behavior: statistical analysis

Group comparisons of behavioral outcomes were made between independent cohorts of animals. For huddling and temperature data, repeated measurements were taken from the same animals over time and analyzed using mixed effects models with time as a repeated measure. For chemogenetic experiments, the same animals were tested sequentially under vehicle and CNO conditions, and within-animal comparisons were made using paired tests. Chemogenetic groups were also compared to WT dams which received neither virus nor CNO. Parametric or non-parametric tests were selected based on sample size and visual inspection of data distributions. No covariates were included in the statistical models.

Csv outputs from Datavyu or ezTrack were analyzed in Python using custom written code. Statistical analyses were performed in GraphPad Prism (version 10.6.1). Group comparisons of independent samples were made using two-tailed Welch’s t-tests, which do not assume equal variances. Sick pup preference scores were compared against zero using one-sample two-tailed t-tests to assess whether preference was significantly above or below chance. Planned pairwise comparisons between preference score groups were made using unpaired two-tailed t-tests, with p-values Bonferroni-corrected for the number of comparisons within each test family. Post-hoc multiple comparisons were performed using Tukey’s method, with adjusted p-values reported. For non-parametric comparisons across multiple groups, a Kruskal-Wallis test was used with Dunn’s correction for multiple comparisons. All analyses for the open field testing were restricted to the final 15 minutes of the open field session to focus on post-habituation behavior. Significance thresholds were set at *p < 0.05, **p < 0.01 unless otherwise noted.

### Virus injection

Mice were anesthetized with isoflurane (1.5-2%) and bilaterally injected with a total of 300 nL of Con-Fon hM4d(Gi) (Addgene, # 183532) for DREADDs experiments or pAAV-CAG-DIO-ChR2(H134R)-eYFP for closed-loop stimulation (Addgene, # 127090)^58^. Virus was delivered through a glass pipette using a Nanoject III (Drummond Scientific, 3-00-207) at 5nl/sec with 150 nL delivered per site for a total of 300 nL per animal. The pipette was held in place for 10 minutes after each injection before withdrawal. Coordinates relative to Bregma were −0.72 AP, +/− 0.12 ML, −4.6 DV. Animals were tested 2-3 weeks post viral injection. Expression was confirmed post hoc and 2 animals was excluded for off-target expression.

pAAV-nEF-Con/Fon DREADD Gi-mCherry was a gift from Karl Deisseroth (Addgene plasmid # 183532; http://n2t.net/addgene: 183532; RRID:Addgene_ 183532). pAAV-CAG-DIO-ChR2(H134R)-eYFP was a gift from Viviana Gradinaru (Addgene plasmid # 127090; http://n2t.net/addgene:127090; RRID:Addgene_127090)

### Fiber implantation

Heterozygous Ntng1-Cre;Oxt-Flp;Ai195 mice were implanted unilaterally with a 400 µm core optical fiber (Thorlabs, CFMC14L05) 100 µm above the left PVN using the coordinates above. For optogenetic experiments, mice were implanted bilaterally with 200 µm core fibers (Thorlabs, CFMLC12L05). These dams were Oxt-Flp;Ai80F mice or Oxt-Cre dams injected bilaterally with Cre-dependent ChR2 in the PVN. Fibers were secured with C&B Metabond dental cement (Parkell). Experiments were performed within 2-3 weeks of surgery, following the same three-chamber preference test protocol. Fiber tip placement was confirmed post hoc.

### Implantation of silicon probes coupled with optic fibers

High-density silicon probes were mounted on metal microdrives as previously described^59^. Silicon probes used in the present study were either 32- or 64-channel 4 shank probes: ASSY-156.1 P-2 (Cambridge Neurotech), Buzsaki32L-H32_21mm (Neuronexus), A2×32-Poly5-10mm-20s-200-100-H64LP_30mm (Neuronexus). For photo-tagging experiments, probes were coupled with a single 100 µm lambda optic fiber (Plexon).

Mice were anesthetized with 1-2.5% isofluorane and implanted with silicon probes coupled with optic fibers in left PVN. A soldered wire was placed over the cerebellum for grounding and reference. Craniotomies were sealed with a mix of dental wax and mineral oil, and a copper mesh cage built around the microdrive provided electrical and mechanical shielding. Animals received Ethiqua, extended release buprenorphine, (0.1 mg/kg). Animals were given at minimum a week to recover before experiments started.

### Histology and imaging

For cFos experiments, each dam was housed with a single injected pup for 2 hours, then isolated without pups for 90 min. Animals were anesthetized with xylazine-ketamine and transcardially perfused with 4% paraformaldehyde. Brains were post-fixed in 4% paraformaldehyde for 2 days and transferred to 1x PBS. Brains were sectioned on a vibratome (Leica VT1000-S) at 50 µm. Free-floating sections were washed three times for 5 min in 0.3% Triton X-100 in PBS (PBST) and blocked for 1 h in 10% normal donkey serum (NDS) in 0.3% PBST. Sections were incubated with either guinea pig anti-cFos (Synaptic Systems, 226 308, 1:4,000) and rabbit anti-oxytocin (Immunostar, 20068, 1:10,000), or rabbit anti-oxytocin (Millipore Sigma, AB911) in 1% NDS in 0.3% PBST for 1 h at room temperature followed by 24 hours at 4°C. Sections were washed three times for 10 min in 0.3% PBST and incubated for 2 hours at room temperature with donkey anti-guinea pig Cy5 (Jackson ImmunoResearch, 1:400) and donkey anti-rabbit Alexa Fluor 488 (Jackson ImmunoResearch, 1:800) or with donkey anti-rabbit IgG Alexa Fluor 405 (Abcam, ab175651) in 1% NDS in 0.3% PBST. Sections were washed twice for 10 min in 0.3% PBST and once for 10 min in PBS, mounted onto slides, counterstained with Hoechst (1:3,000 in PBS) or with DAPI for 10 min in the dark, and washed three times for 10 min in PBS. Slides were air dried, coverslipped with Fluoromount and sealed with clear nail polish. All room temperature incubations and washes were performed on a shaker. Sections were imaged on an Olympus VS120 slide scanner.

### In vivo electrophysiology

Dams were habituated to the three-chamber arena with the chronic silicon probe headstage and fiber optic cable connected for at least 10 minutes for two days prior to testing, with fresh bedding and no pups present. During recordings, dams were tested in the three-chamber preference assay, freely moving in the homecage, or both in sequence. Chemosensory cues were obtained as described above. To test visual cues, pups were placed in a sealed glass jar which acted as a transparent barrier limiting other sensory cues.

Optical stimulation occurred at the end of each recording session. Optotagging stimuli consisted of 5 ms pulses of 473 nm blue light delivered at 0.5 Hz for 200 trials, comprising two repetitions of 100 trials in which laser power increased stepwise across four levels (893 µW up to 3.5 mW).

Raw extracellular voltage traces were spike-sorted using Kilosort4 with default parameters^60^. Manual curation was performed in Phy2^61^. Units were classified as single units based on visual inspection of spike waveform shape, autocorrelogram structure, and recording stability. Accepted units exhibited consistent, physiologically plausible waveforms distinct from light artifacts or electrical noise. Autocorrelograms were required to show a clear refractory period, defined as negligible spiking within 2 ms of a reference spike relative to mean firing rate. Units that exhibited intermittent appearance and disappearance across the recording session were classified as multi-unit activity and excluded. Following curation, units with a mean baseline firing rate below 0.3 Hz were excluded from subsequent analyses.

To classify units as optically sensitive, spike times were binned at 1 ms resolution within a window of −50 to +50 ms relative to pulse onset. Firing rates within each bin were z-scored against the mean and standard deviation of the pre-stimulus baseline (−50 to 0 ms). A unit was classified as an oxytocin neuron if at least 2 consecutive bins within the light delivery and 2 ms post-offset window exceeded a z-score threshold of 2.58 (p < 0.01). All remaining units recorded on the same probe were retained as unidentified PVN neurons for within-experiment comparison.

To characterize population-level neural dynamics relative to chamber entry and exit, spike trains were binned at 100 ms resolution and aligned to the onset and offset of each behavioral trial within a ±2 s peri-event window. Peri-stimulus time histograms (PSTHs) were constructed for each neuron by averaging across all trials of a given type. Gaussian smoothing was applied to each neuron’s PSTH for visualizations (σ = 1 bin, 100 ms). To account for differences in baseline firing rate and firing rate variability across neurons, each neuron’s PSTH was z-score normalized. The mean and standard deviation of the firing rate were computed within a pre-trial baseline window of −2 to −1 s relative to event onset, and these values were used to express the PSTH in units of standard deviations from baseline. This normalization was applied identically across all trial types. For each neuron, the baseline mean z-scored firing rate was subtracted from the neuron’s PSTH. The corrected individual PSTHs were then averaged across neurons (pooled across sessions) to yield population mean±SEM traces. This baseline correction step was used for visualization only; all statistical analyses were performed on uncorrected z-scored data.

To quantify anticipatory neural activity, mean firing rate was computed for each neuron within a pre-entry anticipatory window (−0.5 to 0.0 s relative to chamber entry onset) and a preceding baseline window (−1 to −0.6 s). The anticipatory delta was defined as the difference between these two means (anticipatory − baseline, in Hz), yielding a per-neuron measure of net firing rate change above pre-trial baseline. This was computed separately for LPS and saline trial types. For each recording session, the fraction of neurons with a positive LPS anticipatory delta (delta > 0) was calculated as a session-level summary metric. This proportion reflects the degree to which the Oxt or unIDd population showed net excitation during the anticipatory period preceding entry into the LPS pup chamber. Neurons were classified into four mutually exclusive groups using a threshold of Δ firing rate > 0 applied independently to each condition: LPS-selective (LPS delta > 0 and saline delta ≤ 0), saline-selective (saline delta > 0 and LPS delta ≤ 0), both (delta > 0 for both conditions), and neither (delta ≤ 0 for both conditions).

To assess whether oxytocin neuron population activity during the anticipatory window could predict the dam’s upcoming chamber choice on individual trials, a linear support vector machine (LinearSVC, scikit-learn) was trained to classify LPS versus saline chamber entries using anticipatory firing rates as features. For each session, a feature vector was constructed by computing the mean firing rate of each oxytocin neuron in the anticipatory window (−0.5 to 0 sec relative to chamber entry) across trials. Decoding was performed independently per session using stratified 5-fold cross-validation, and balanced accuracy was used as the performance metric to account for mild trial count imbalances across conditions. Sessions with fewer than 4 oxytocin neurons were excluded, yielding 5 sessions (4 - 33 oxytocin neurons per session, 10–64 trials per session). Decoder performance was aggregated as mean ± SEM across sessions.

Statistical significance was assessed by a label-shuffle permutation test (10,000 permutations), in which trial labels were randomly shuffled within each session and the full cross-validation procedure was repeated; the p-value was computed as the fraction of permuted mean accuracies exceeding the observed mean accuracy. An identical pipeline was applied independently to unIDd neurons as a within-experiment specificity control, and to a combined oxytocin + unIDd feature matrix to assess whether the broader PVN population carried additional decodable information beyond oxytocin neurons alone.

To characterize how coordination among oxytocin, unidentified, and mixed neuron pairs evolved around chamber entry, Pearson correlations were computed in a sliding window framework. Neural activity was aligned to chamber entry (−2 to +2 s, 100 ms bins). For each neuron pair within a session, correlations were computed on trial-averaged firing rate within successive 700 ms windows stepped at 500 ms intervals across the full epoch. Trial-averaged responses were used rather than single-trial activity. Three pair types were analyzed: Oxt–Oxt, unIDd–unIDd, and mixed (Oxt–unIDd). Correlations were computed within session and averaged across sessions. Statistical significance of each pair comparison was assessed by a shuffle test (1,000 trial-label permutations, two-tailed, α=0.05).

The relationship between the session-level anticipatory fraction and behavioral sick pup preference was assessed using Spearman rank correlation. A one-sided test was used (H₁: ρ > 0), motivated by the a priori hypothesis that greater anticipatory oxytocin population activity would predict stronger preference for the sick pup. A bootstrap confidence interval was constructed by resampling sessions with replacement over 10,000 iterations. The bootstrap p-value was computed as the proportion of resampled correlation coefficients falling at or below zero. An ordinary least-squares regression line was fit to the data for visualization.

For sensory modality comparisons, a separate PCA was performed to characterize how population dynamics differed across stimulus conditions varying in sensory content. Trial-averaged firing rates were computed per neuron per condition, normalized to zero mean and unit variance across the analysis window at the single-trial level prior to averaging, and again at the population level prior to PCA, to equalize both trial-to-trial and neuron-to-neuron variance contributions. Activity was binned at 0.1s resolution and smoothed with a Gaussian kernel (σ = 2) prior to PCA. The PC space was defined by fitting PCA on the multimodal LPS population activity matrix, organized as (neurons × time bins), retaining the top three components which explained 60.9% and 58.7% of population variance for oxytocin and unIDd neurons respectively. All other conditions were projected into this fixed space without refitting, allowing direct comparison of how strongly each condition engaged the multimodal LPS subspace. Analyses were performed separately for oxytocin and unidentified neuron populations. For visual and chemosensory conditions, only neurons recorded in sessions containing both cup and the respective modality were included, resulting in modality-specific neuron subsets (visual LPS: n=24 neurons, 3 sessions; chemosensory LPS: n=29 neurons, 3 sessions). Neurons were pooled across sessions prior to PCA. The PC1 projection magnitude during the anticipatory window (−0.5 to 0s relative to entry) was computed for each projected condition and expressed as a fraction of the multimodal LPS reference projection, providing a scalar summary of subspace engagement per condition.

### Closed-loop optogenetic stimulation

The dam was tracked online in Bonsai (v2.9.0). Three regions were drawn over the arena, comprising the middle chamber, a rectangular stimulation zone 6.4 cm deep spanning the middle chamber before the opening of one side chamber, and the target chamber beyond that zone. Each region was HSV thresholded on every frame and the dam was scored as present when her area within that region exceeded a fixed criterion. Light was delivered only on entry and not exit. Bonsai drove a TTL through an Arduino that triggered a Pulse Pal (v2, Sanworks) and drove an LED within the camera’s field of view. The Pulse Pal gated a 473 nm laser to deliver 10 ms pulses with a 40 ms interpulse interval for 20 Hz stimulation at 4 mW measured at the fiber tip. In sessions with an LPS- and a saline-injected pup, stimulation was triggered only at the saline pup chamber. In sessions with empty cups, stimulation was triggered matching the side stimulated in the LPS vs. saline sessions.

### Brain slice preparation

Artificial cerebrospinal fluid (ACSF) and protective dissection ACSF (dACSF) were always oxygenated with a 95% O_2_ and 5% CO_2_ mixture. Mice were deeply anaesthetized with isoflurane (5% for 5 min, inhaled) and perfused transcardially with ∼20 ml of ice-cold NMDG-based dACSF containing (in mM): NMDG 93, KCl 2.5, NaH_2_PO_4_ 1.25, NaHCO_3_ 30, HEPES 20, glucose 25, thiourea 2, Na-ascorbate 5, Na-pyruvate 3, CaCl_2_ 0.5, MgCl_2_ 10. Brains were then rapidly removed and 250 μm thick coronal slices were cut (vibratome, Leica VT1200S) at low speed (0.1 mm/s) and blade vibration amplitude (1 mm) in ice-cold dACSF. Slices were transferred to an immersed-type holding chamber and maintained in ACSF containing the following (in mM): NaCl 125, KCl 2.5, NaH_2_PO4 1.25, NaHCO_3_ 25, glucose 22.5, Na-ascorbate 1, Na-pyruvate 3, CaCl_2_ 2, MgCl_2_ 1. Slices were incubated at 32°C for ∼30 min and then maintained at room temperature for at least 30 min prior to recordings.

### Whole-cell recordings

Individual slices were transferred to a recording chamber perfused with ACSF at 2 to 5 ml/min (peristaltic pump, Watson Marlow) at 30°C (in-line heater, Warner Instruments TC-324B). Tissue was visualized under an upright microscope (Zeiss Examiner A1 or Olympus BX51WI) equipped with DIC contrast at 5x to 40x magnification with additional zoom optics 1 to 2.5x and captured by a video camera (Hamamatsu ORCA-spark or ORCA-flash4.0). The headstage connected to the recording electrodes were mounted on motorized micromanipulators (Luigs and Neumann GmbH). Patch-clamp recordings were performed with potassium-based intracellular solution containing the following (in mM): K-methyl sulfonate 135, KCl 5, EGTA-KOH 0.1, HEPES 10, NaCl 2, MgATP 5, Na_2_GTP 0.4, Na_2_-phosphocreatine 10, and biocytin (4 mg/ml) with a pH of 7.35 and osmolarity of 300mOsm l^−1^. Gigaohm seals were formed and whole-cell recordings were obtained from PVN labelled (red or green) magnocellular or parvocellular soma (visual patch). Pipettes were pulled with P-1000 micropipette puller (Sutter Instruments) from borosilicate glass capillaries with filament (outer diameter of 1.5 mm and an inner diameter of 0.86 mm; Sutter, BF150-86-10) and open tip pipette resistances were 2 to 5 megaohms. Access resistance was calculated with brief current steps and recordings were excluded if <20 megaohms. Bridge-balance was applied across all recordings, and the membrane potential was held at −70 mV in current-clamp mode. The liquid junction potential was <10 mV and not corrected for. To measure firing and sag properties of the neurons, we injected depolarizing and hyperpolarizing currents into the patch-clamped neurons held at −70mV. Data was obtained using Mutliclamp 700B amplified (Molecular Devices), sampled at 10kHz, digitized using Digidata 1550B AD/DA board (Molecular Devices), and acquired with pClamp 10 (Molecular Devices).

Electrophysiological recordings were analyzed using Igor Pro 8.0.4.2 (Wavemetrics) and MATLAB 2024 (MathWorks) using custom-written scripts. Spike latency was measured as the time (ms) from the onset of depolarization to the first detected action potential. Half-width was measured as the full width (ms) at half-maximal amplitude between threshold and peak. Rheobase was measured as the minimal amount of current injected (pA) for a spike. Spike threshold was measured as the voltage (mV) at 5% maximal acceleration of the rising phase of the first spike. Interspike interval (ISI) was measured as the time (ms) between the first two spikes detected at 1.5x rheobase, used as a measure of steady state. Spike latency, half-width, and spike threshold are measured and reported at rheobase. All graphs and corresponding statistics were generated using GraphPad Prism.The experimenter was blind to the mouse genotype during ex vivo electrophysiology experiments and analysis.

### Fiber photometry

Mice were tethered with an optical fiber which had 400 Hz blue light delivered from a 470 nm LED (Thorlabs) connected to an LED driver (Thorlabs) to excite GCaMP7s. A control 330 Hz light was delivered from a 405 nm LED connected to a second LED driver. Light passed through 405 nm and 469 nm excitation filters via a dichroic mirror. Emitted light traveled back through the same fiber through a dichroic mirror, 525 nm emission filter, and a zooming lens (Thorlabs, SM1NR05) to a femtowatt silicon photoreceiver (Newport, 2151). Recordings were performed using an RX8 Multi-I/O Processor and Synapse software (Tucker-Davis Technologies). Analog readout was low-pass filtered at 10 Hz. Animals were tethered to optic patch cable and recorded for a baseline of 5-10 minutes in the dark. Photometry sessions were recorded at 30 fps and behavioral epochs were manually handscored using Datavyu. Signals were normalized to the 405 nm isosbestic signal. The fluorescence signal was converted to z-score. Custom Python code was used to align video to fluorescence signal.

## Acknowledgements

We thank G. Buzsaki, A. LeMessurier, R. Huzsar, R. Machold, S. Schwab, T. Sippy, R.W. Tsien, and M. Voroslakos for comments, discussions, and/or technical assistance. We thank the Dolen, Tsien, and Wang labs for mice. We also thank the NYU Langone Genotyping Core for experimental services.

## Author information

## Funding

NIH NINDS 1F99NS139546 (AYC)

NINDS CTSA 2TL1TR1447 (AYC)

NIH CTSA 5TL1TR001447 (AYC)

NINDS 5T32NS 86750 (AYC)

NIH NINDS U19 NS107616 (RCF)

NIH NICHD R01 HD088411 (RCF)

NIH NINDS R34 NS138066 (RCF)

Human Frontier Science Program (RCF)

NIH NIA 1R01AG094086 (JB)

NIH NINDS RM1 COMBINE 5RM1NS132981 (JB)

NIH 5T32MH019524 (KO)

## Contributions

Conceptualization: AYC, RCF

Methodology: AYC, KQL, KMO, JB, RCF

Investigation: AYC, KQL, GK, KMO

Visualization: AYC

Funding acquisition: AYC, JB, RCF

Project administration: JB, RCF

Supervision: RCF

Writing – original draft: AYC

Writing – review and editing: AYC, RCF

## Competing Interests

None

## Data and materials availability

All data supporting the findings of this study will be made publicly available on the DANDI Archive and figshare upon publication. Analysis code will be made available on GitHub upon publication. All other materials are available from the corresponding author upon request.

## Supplementary Figures

**Fig. S1.**
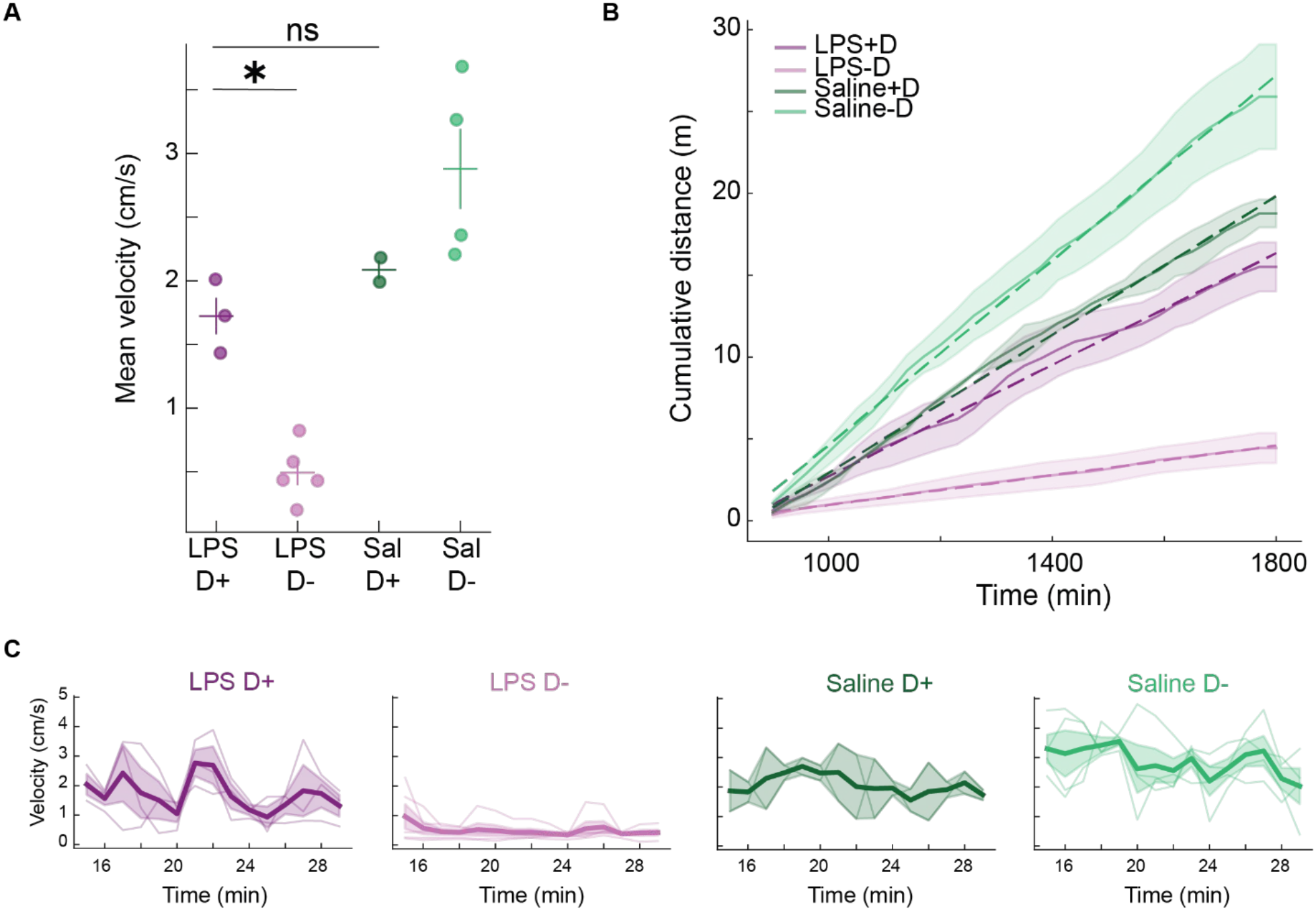
LPS pups previously housed with a dam show recovery in speed and cumulative distance. (**A**) Mean velocity during open field test. LPS D+, 1.7±0.1 cm/s, LPS D-, 0.5±0.1 cm/s, Saline D+, 2.1±0.1 cm/s, Saline D-, 2.9±0.3 cm/s. two-tailed Welch’s t-test with Benjamini-Hochberg correction, LPS D+ vs. LPS D-, p=0.01, LPS D+ vs. Saline D+, p=0.16. (**B**) Cumulative distance was modeled using a linear mixed model with treatment (LPS vs. saline), dam presence (with vs. without dam), time bin, and all interactions as fixed effects, and random intercepts and slopes for time bin by animal. Pups housed without a dam showed greater cumulative distance overall (β=1078.6, SE=353.1, z=3.06, p=0.002), and this effect was significantly modulated by treatment (treatment × dam interaction: β=−1616.0, SE=547.7, z=−2.95, p=0.003). (**C**) Velocity over time for LPS-injected pups who were housed with a dam (LPS D+), without a dam (LPS D-), or saline pups who were housed with a dam (Saline D+) or without a dam (Saline D-).

**Fig. S2.**
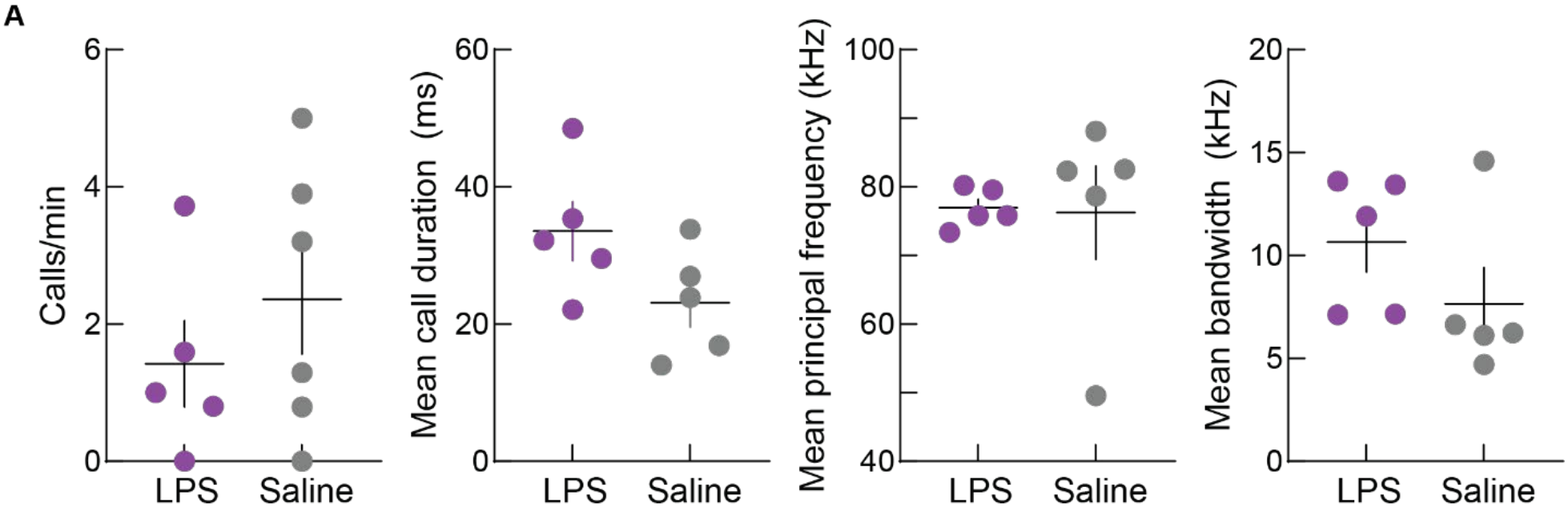
Pup vocalization rate and acoustic features following LPS or saline injection. **(A)** P14 juvenile vocalization rates (LPS: 1.4±0.6 calls/min, N=5; saline: 2.4±0.8 calls/min, N=6), mean individual syllable duration (LPS: 33.6±4.3 ms, N=5; saline: 23.1±3.5 ms, N=5), mean principal frequency (LPS: 77.0±1.3 kHz, N=5; saline: 76.3± 6.8 kHz, N=5), and mean bandwidth (LPS: 10.7±1.5 kHz, N=5; saline: 7.6±1.8 kHz, N=5) for LPS and saline-injected pups without the dam present. One LPS juvenile and one saline juvenile each had zero vocalizations and were excluded from call feature analysis. Data are mean±SEM.

**Fig. S3.**
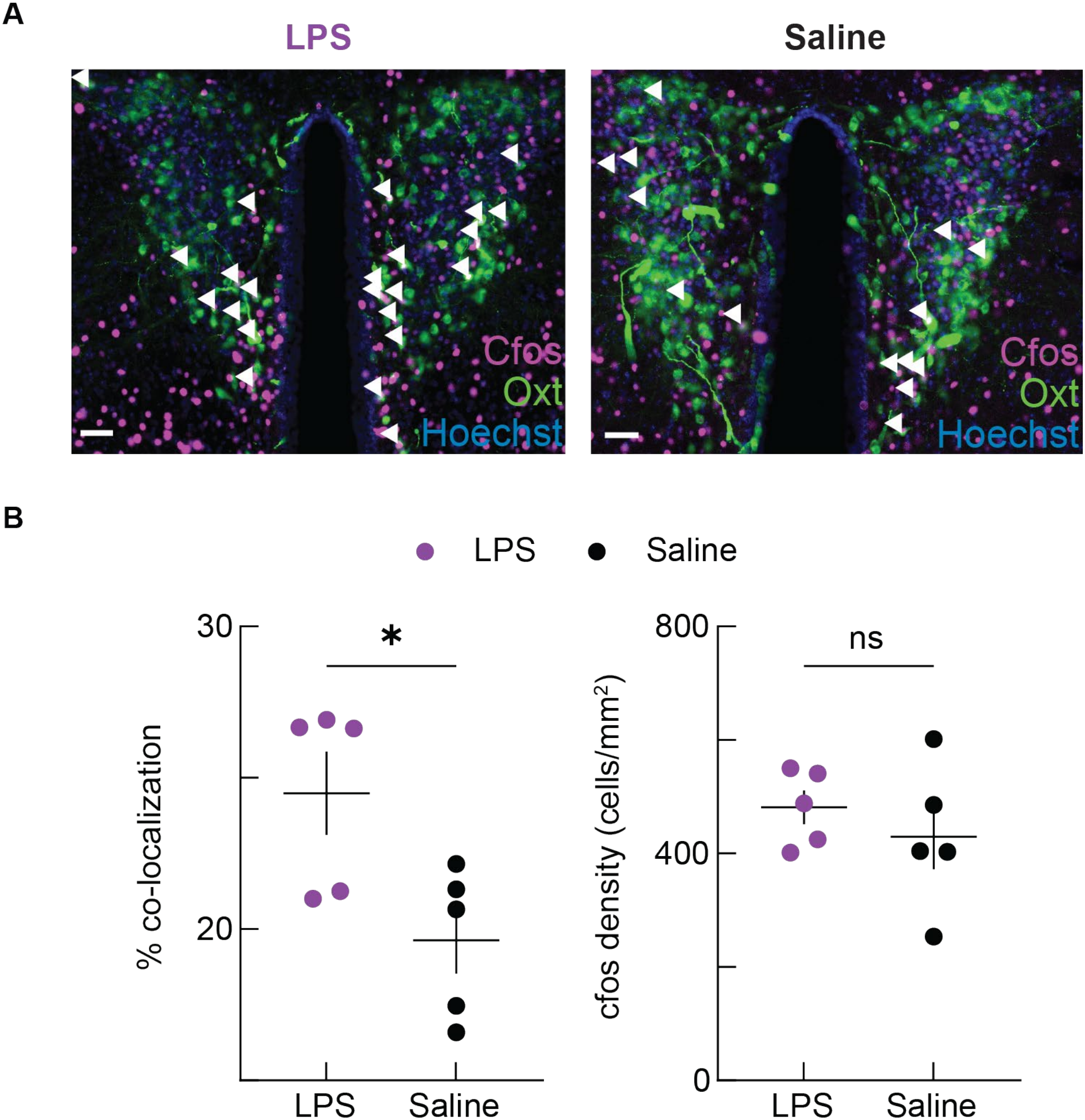
Sick pup interaction increases cFos expression in oxytocin neurons. (**A**) Example images of cFos (magenta), oxytocin (green), and Hoechst (blue) in the PVN of dams that interacted with an LPS-injected (left) or a saline-injected (right) pup. White triangles indicate oxytocin neurons co-labeled with cFos. Scale bar, 50µm. (**B**) Dams that interacted with an LPS-injected pup showed a higher proportion of cFos-positive oxytocin neurons (LPS=24.5±1.4%, saline=19.6±1.1%, unpaired Welch’s t-test, t=2.8, df=7.6, p=0.026, R^2^=0.5. Cfos density had no significant difference (LPS=481±29.9 cells/mm^2^, saline=430±57 cells/mm^2^, unpaired Welch’s t-test, t=0.8, df=6, p=0.5, R^2^=0.1). N=5 per group. Data are mean±SEM

**Fig. S4.**
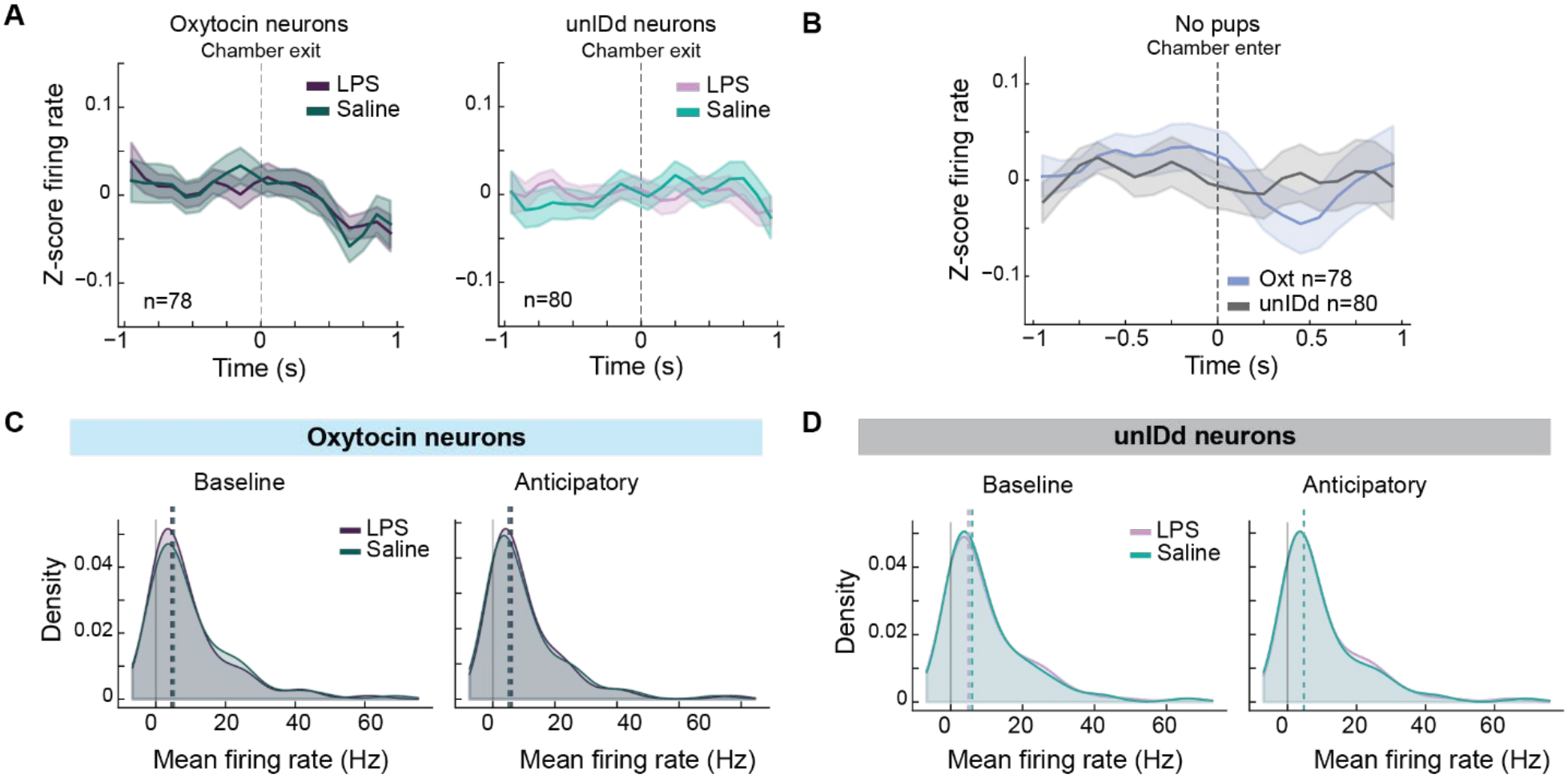
Oxytocin neuron anticipatory activity is specific to LPS pup chamber entry. (**A**) Population PSTHs of baseline z-scored firing rate for oxytocin and unIDd neurons aligned to chamber exit. (**B**) Population PSTHs aligned to chamber entry in the absence of pups. (**C**, **D**) Firing rate distributions at baseline (−1 to −0.5 s) and anticipatory (−0.5 to 0 s) windows aligned to chamber entry for LPS-pup versus saline-pup trials, for oxytocin neurons (C) and unIDd neurons (D). Neither population showed a significant difference in firing rate. Paired Wilcoxon signed-rank test; oxytocin neurons: baseline p=0.14, anticipatory p=0.89; unIDd neurons: baseline p=0.89, anticipatory p=0.69; multiple comparisons corrected using Benjamini-Hochberg FDR; n=78 oxytocin neurons, n=80 unIDd neurons.

**Fig. S5.**
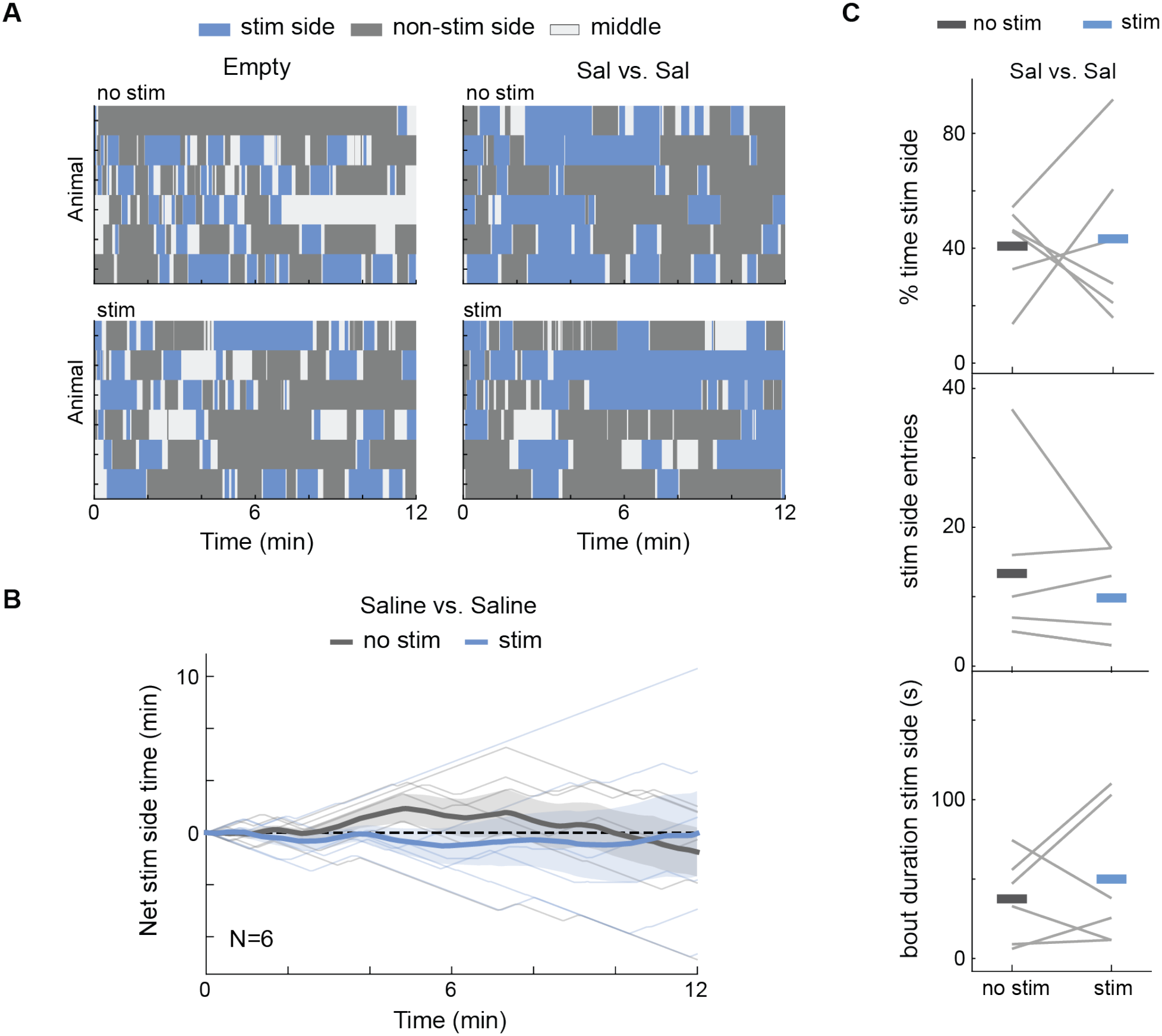
Closed-loop stimulation of oxytocin neurons does not drive chamber preference without a sick pup. (**A**) Chamber occupancy of each dam with two empty cups (left) or two saline-injected pups (right), without stimulation (top) or with stimulation (bottom). Blue marks the stimulated side, gray the unstimulated side, and white the middle chamber. The stimulated side matched across trial types. (**B**) Cumulative net time spent on the stimulated side for saline vs. saline trials. Stimulation did not change net stim side time (no stim:-1.2±1.6 min, stim:−0.06±2.7 min, p=1.0). (**C**) % time (top; no stim=40.7±6.2%, stim=43.3±11.8%, p=0.8), entries (middle; no stim=13.3±5.0 entries, stim=9.8±2.7 entries, p=0.4), and mean bout duration (bottom; no stim=37.6±11.0 sec, stim=50.0±18.4 sec, p=0.6) on the stimulated side for saline vs. saline trials. Data are mean±SEM. Paired two-sided Wilcoxon tests, N=6 dams.

**Fig. S6.**
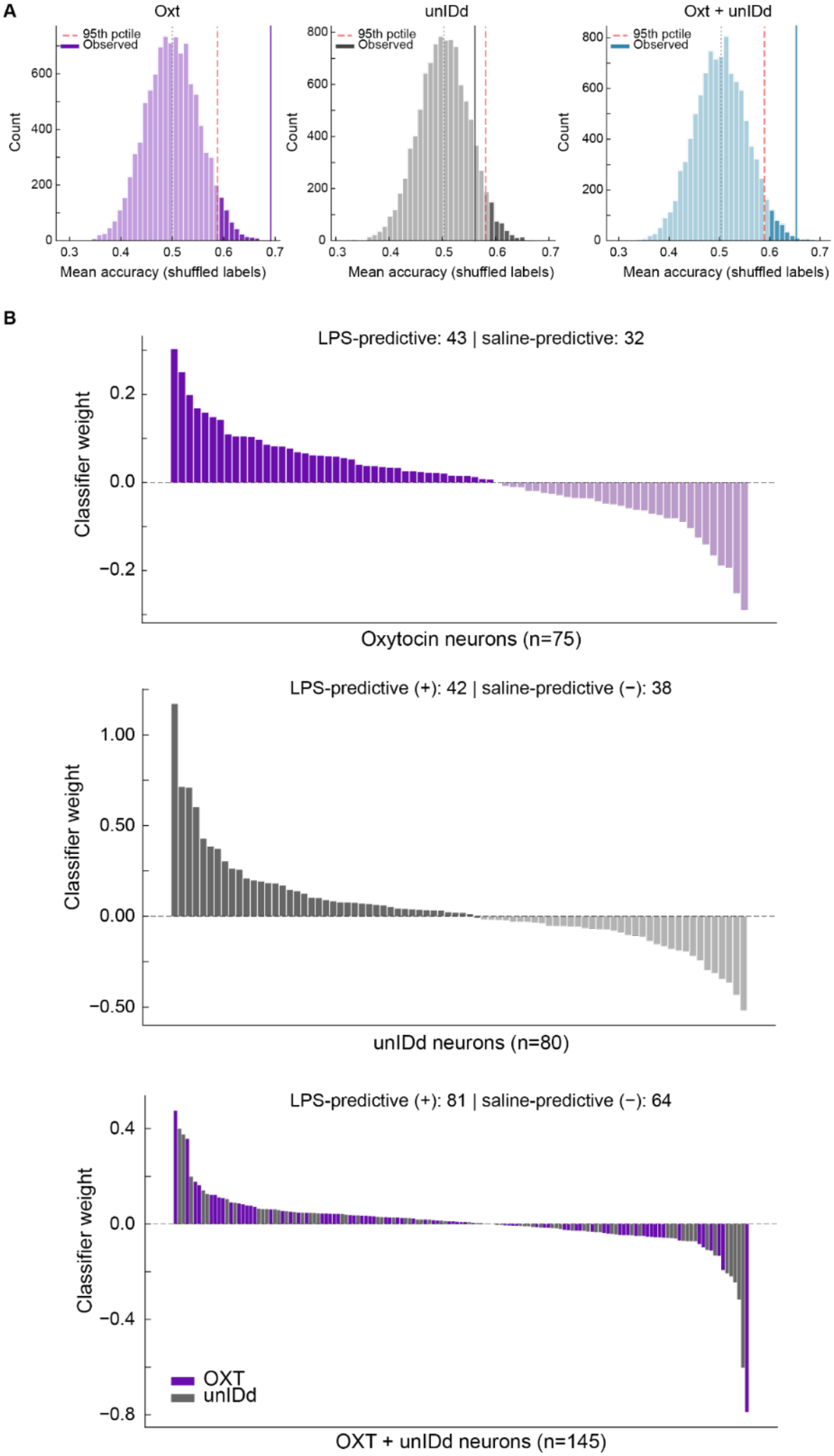
Decoder null distributions and SVM feature weights. (**A**) Histogram of mean decoding accuracy across label-shuffled permutations for linear SVM decoders trained on mean anticipatory firing rate (−0.5 to 0 s) to discriminate LPS from saline trials. Observed accuracy (vertical line) is shown relative to the null for oxytocin (left), unIDd (middle), and combined (“Oxt + unIDd”, right) populations. (**B**) Linear SVM classifier weights for individual neurons, sorted by weight magnitude, for decoders built on oxytocin (top), unIDd (middle), or all (bottom) units. Positive weights indicate neurons whose anticipatory firing rate was predictive of LPS approach; negative weights indicate saline-predictive neurons.

**Fig. S7.**
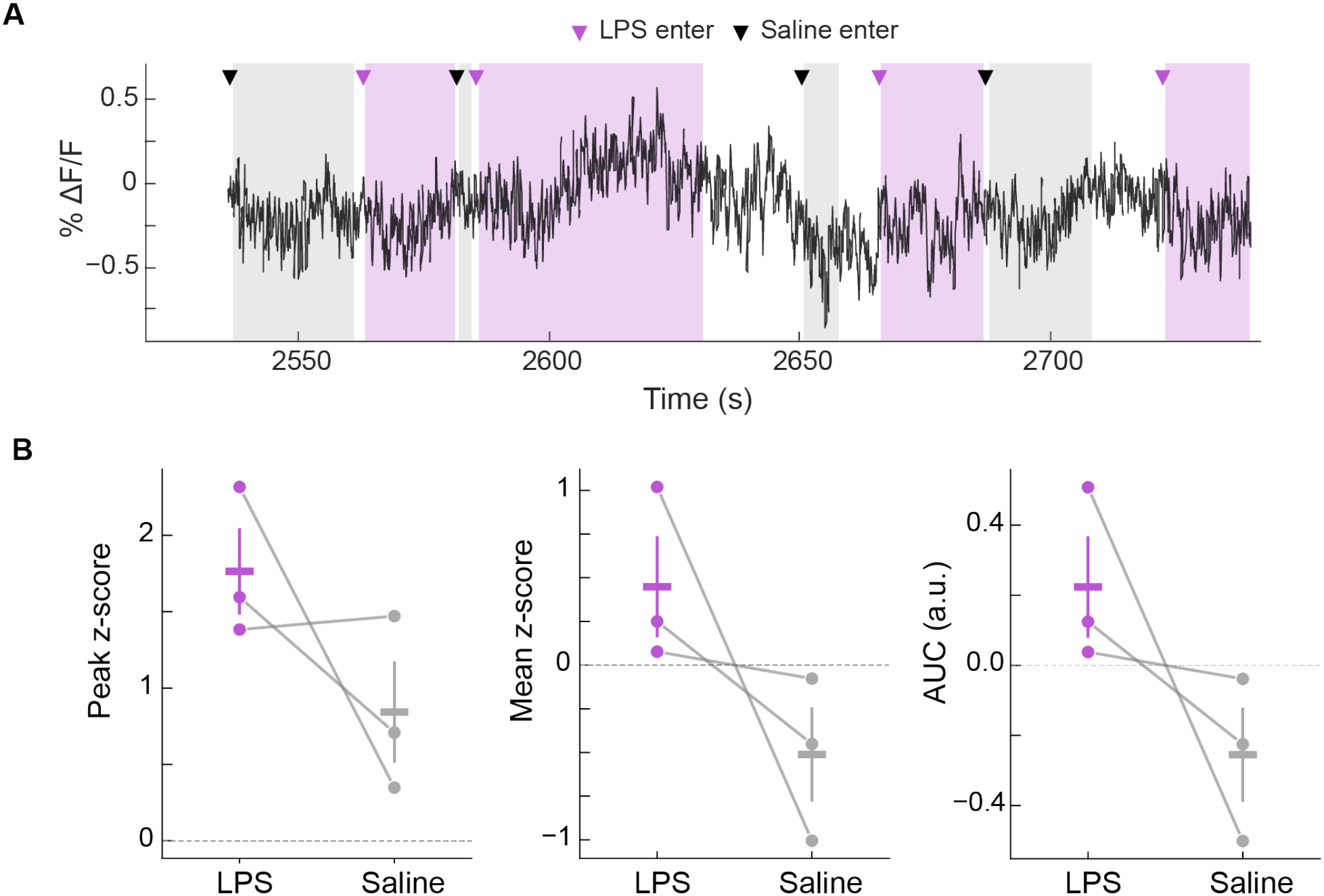
Parvo OT neurons show increase during sick pup approach. (**A**) Example photometry trace during a recording session. Magenta triangles mark 500 ms prior to LPS chamber entry; black triangles mark 500 ms prior to saline chamber entry. Signal shown as % ΔF/F. (**B)** Peak z-score (LPS: 1.88±0.26, saline: 0.83±0.27), mean-z-score (LPS: 0.42±0.26, saline: −0.55±0.2), and area under curve (AUC; LPS: 0.21±0.13, saline: −0.27±0.12) of parvo OT neurons −0.5 to 0 sec before chamber entry. N=3 mice.

## Notes

### Competing Interest Statement

The authors have declared no competing interest.

